# E3 ubiquitin ligase CHIP governs triage of non-native proteins by hampering Hsp70-substrate binding and folding

**DOI:** 10.64898/2026.12.15.774162

**Authors:** Filip Kuś, Verian Bader, Agnieszka A. Kłosowska, Konstanze F. Winklhofer, Krzysztof Liberek

## Abstract

E3 ubiquitin ligase CHIP (Carboxy-terminus of Hsc70 interacting protein) is a co-chaperone of Hsp70, a major human cytosolic chaperone. CHIP binds directly to Hsp70 and ubiquitylates chaperone’s substrates, non-native proteins, targeting them to proteasomal degradation. As such, CHIP plays a key role in promoting degradation of non-native proteins over their Hsp70-mediated folding, a regulatory process termed “protein triage”. However, the molecular details underlying the CHIP-Hsp70 mediated triage are not fully understood. Here, using FLIM-FRET imaging, and real-time biolayer interferometry to monitor CHIP-Hsp70 interactions on non-native substrate, we uncover the mechanistic basis of the interplay between the Hsp70 and CHIP that underlies triage. We show that after CHIP-Hsp70 complex assemble on the substrate, CHIP ubiquitin ligase activity impairs Hsp70-substrate interactions. Ubiquitylation of both the substrate and the Hsp70 promotes dissociation of Hsp70 from the substrate, restricts substrate binding and, consequently, inhibits the folding. These findings identify CHIP-mediated ubiquitylation as a molecular switch that biases protein triage toward ubiquitylation and degradation by suppressing Hsp70 chaperone activity.

**Significance statement:** Cellular proteostasis relies on protein quality control networks, where molecular chaperones such as Hsp70 and the ubiquitin-proteasome system (UPS) determine the fate of non-native proteins. The E3 ubiquitin ligase CHIP, an Hsp70 co-chaperone, directs Hsp70-bound substrates toward UPS-mediated degradation instead of Hsp70-mediated folding, yet the molecular mechanisms governing this triage decision remain unclear. Here, we uncover mechanisms by which CHIP activity promotes substrate ubiquitylation over refolding. CHIP-mediated ubiquitylation triggers Hsp70 dissociation from substrates and reduces substrate-binding capacity of ubiquitylated Hsp70. Additionally, ubiquitylated substrates are inefficiently recognized by Hsp70, resulting in impaired disaggregation and folding. These findings identify CHIP ubiquitylation as a molecular switch that suppresses Hsp70-mediated recovery and promotes substrate ubiquitylation, clarifying fundamental mechanisms of protein triage and proteostasis maintenance.

## Introduction

Molecular chaperones play a central role in the protein quality control (PQC) by aiding in protein folding, preventing misfolding and aggregation, and facilitating disaggregation and disposal of damaged and aggregated proteins (1). Hsp70 (and it’s constitutive paralog Hsc70) is a central chaperone in human cellular PQC. Hsp70 functions in a range of cellular activities, such as proteins translocation, assembly and disassembly of protein complexes, and it is also essential in solubilizing aggregates and folding of newly synthesized proteins or misfolded proteins (2, 3). Hsp70 also cooperates with the cellular degradation machineries to direct aberrant proteins to clearance (2).

Hsp70 activity is regulated by a network of co-chaperones, including J-domain proteins (JDP) and nucleotide exchange factors (NEFs) (4). Firstly, JDPs recognize a substrate and facilitate the recruitment of Hsp70 (5). JDPs promote ATP hydrolysis in the nucleotide-binding domain (NBD) of Hsp70, which triggers Hsp70 conformational change that includes substrate-binding domain (SBD) closure, trapping the substrate in the substrate-binding pocket in the SBD (4). NEFs facilitate the release of ADP from Hsp70 NBD. Subsequent ATP binding resets the SBD to an open conformation, promoting substrate release and allowing another chaperoning cycle (4, 5).

The functional diversity of Hsp70 activities is tuned by specialized features of co-chaperones. JDPs are grouped into distinct classes, and functional differences between class A and B further regulate recruitment of Hsp70 to the substrate. Class B JDPs interact with the C-terminal EEVD motif of Hsp70 which relieves their autoinhibitory mechanism and allows for dense Hsp70 loading on protein aggregates (6, 7). Such dense recruitment of Hsp70 on the aggregate (Hsp70 clustering) mediated by class B JDPs promotes efficient disaggregation of amyloids and amorphous protein aggregates (6–8). Likewise, NEFs of the Hsp110 family increase Hsp70 binding to the aggregate and enhance the aggregate remodeling into smaller assemblies, which promotes disaggregation (9). Eventually, cellular protein aggregates can be disaggregated by the JDP/Hsp70/NEF disaggregation machinery, or degraded through cellular degradation pathways (10, 11).

Apart from core JDP and NEF co-chaperones, Hsp70 also collaborates with specialized co-chaperones, such as E3 ubiquitin ligase CHIP (carboxyl terminus of heat shock protein 70-interacting protein). CHIP links molecular chaperones with the ubiquitin/proteasome system (UPS) by ubiquitylating Hsp70-bound substrates, marking them for proteasomal degradation (12, 13). CHIP ubiquitylation activity requires cooperation with enzymes of the ubiquitylation cascade: E1 for ubiquitin activation, and E2 for ubiquitin conjugation with the substrate (14). CHIP can cooperate with several E2 enzymes, for example those of the Ube2D family, which is involved in diverse functions including managing proteostasis during aging (15, 16). CHIP belongs to the family of U-box E3 ubiquitin ligases, carrying a catalytic U-box domain responsible for ubiquitylation. CHIP also contains three tandem tetratricopeptide repeat (TPR) motifs, a common motif in co-chaperones of Hsp70, through which CHIP binds the EEVD motif of Hsp70 (17). Thus, CHIP competes for the EEVD motif of Hsp70 with other co-chaperones, such as class B JDPs. It was shown that DNAJB4, a member of class B JDPs, inhibits the ubiquitylation activity of Hsp70-CHIP complex. Likewise, CHIP suppresses the refolding activity of Hsp70-DNAJB4 complex (18). The co-chaperones of the NEF family also impact CHIP by attenuating its activity when complexed with Hsp70 (19, 20).

In addition to the interplay between the co-chaperones, CHIP also directly regulates Hsp70 activity. CHIP reduces the rate of ATP hydrolysis by Hsp70, thus affecting it’s cycle and refolding efficiency (21). CHIP also ubiquitylates Hsp70, which was proposed to serve as a mechanism to control the available pool of Hsp70 molecules, especially during the recovery from stress (22). Conversely, the interaction between Hsp70 and CHIP maintains CHIP in its the dimeric conformation, necessary for ubiquitylation of Hsp70 substrates. At low Hsp70 concentrations, e.g. after recovery from stress, autoubiquitylation of CHIP results in its transition to monomeric state and change in functional specificity, toward chaperone-independent ubiquitylation (17). Interactions between Hsp70 and CHIP are therefore dynamic, and influenced by local co-chaperones concentrations, levels of Hsp70 and oligomeric state of CHIP. This dynamic Hsp70-CHIP co-regulation, as well as interactions between Hsp70 and its various co-chaperones influence the fate of misfolded and aggregated proteins, alternating between disaggregation-refolding and ubiquitylation-degradation: a decision process termed protein triage.

Due to the complexity of the Hsp70 and its co-chaperones network the molecular mechanisms of triage regulation are unclear. CHIP activity biases the outcome of triage toward ubiquitylation and degradation, but several details of this process remain poorly understood. It is not known how the complex of CHIP and Hsp70 assemble on its substrate in the presence of different co-chaperones; what are the dynamics of Hsp70-CHIP interactions during substrate engagement; it also remains obscure how CHIP and ubiquitylation influence substrate recognition by Hsp70. In this work we aimed to address these questions and dissect how CHIP regulates Hsp70 during the handling of non-native proteins. We show that upon CHIP-Hsp70 complex assembly on the substrate, ubiquitylation of both the substrate and Hsp70 by CHIP triggers dissociation of Hsp70 from the substrate. Ubiquitylated substrate is no longer effectively recognized by Hsp70, which hinders Hsp70-mediated folding and disaggregation. Together, these results suggest that the activity of CHIP directly dictates the triage outcome of non-native proteins through the obstruction of the Hsp70 system.

## Results

### Interactions between Hsc70 and CHIP are dynamic upon proteotoxic stress

We first set out to characterize the interactions between Hsc70 and CHIP in the presence of a misfolded substrate in living cells. Specifically, we asked if Hsc70 and CHIP form complexes on the substrate, what is the stability of these complexes, and how ubiquitylation activity of CHIP impacts Hsc70-CHIP interactions. As a model substrate for both Hsc70 and CHIP, we used the conformationally destabilized double mutant of firefly luciferase FlucDM (R188Q, R261Q) (23) that we fused with HaloTag. Proteotoxic stress, such as high temperature (43 °C) induces misfolding and aggregation of the FlucDM reporter (24). Staining with TMR, a HaloTag-specific dye, revealed formation of FlucDM foci in HeLa cells, transiently transfected with FlucDM reporter, after 2 h heat stress at 43 °C (Fig. 1A). Such destabilized FlucDM also loses its enzymatic activity (SI Appendix, Fig. S1A). This reporter protein served us as a platform to track Hsc70-CHIP interactions on a non-native, aggregated substrate. We hypothesized that these interaction would be dynamic, reflecting the established interplay between Hsc70, CHIP and other co-chaperones (17, 21). To analyze how the Hsc70-CHIP complexes assemble, and how they dissociate in cells subjected to stress, we used FLIM-FRET microscopy, an approach where FRET signal is monitored in living cells over time based on the change in the fluorescence lifetime of the donor molecules. Unlike intensity-based FRET, fluorescence lifetime measurements are insensitive to variations in fluorophore concentration and excitation intensity (25), making FLIM-FRET a more reliable approach for tracking dynamic interactions.

**Figure 1.**
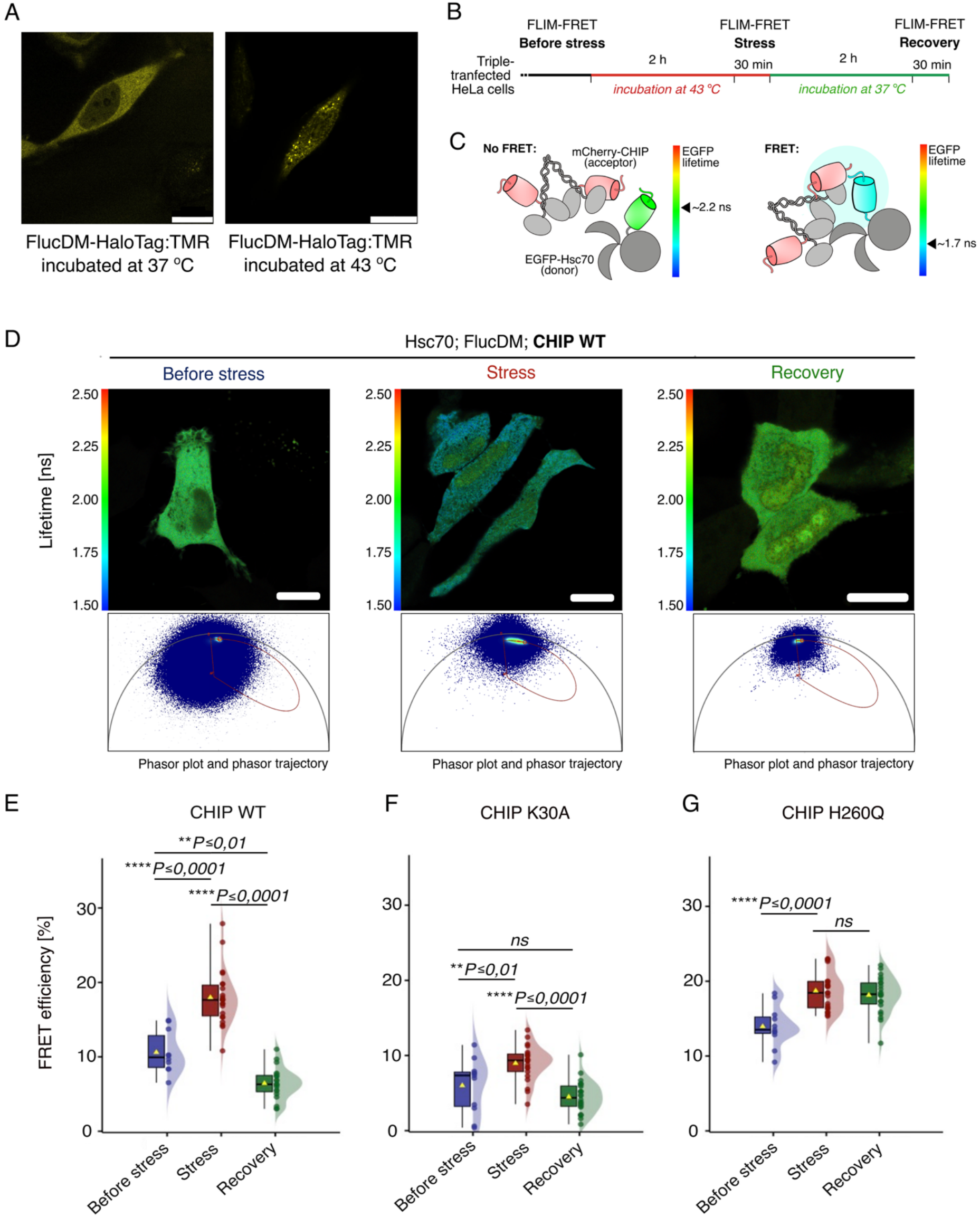
FLIM-FRET analysis of Hsp70-CHIP interactions on aggregated FlucDM. **(A)** Images of HeLa cells transiently transfected with FlucDM-HaloTag stained with HaloTag specific TMR dye and incubated at 37 °C or 43 °C for 2 hours. Aggregates of FlucDM reporter are visible as yellow foci. Scale bar: 15 μm. **(B)** Scheme of the FLIM-FRET experiment. **(C)** Schematic representation of FLIM-FRET between EGFP-Hsc70 and mCherry-CHIP. FRET results in the decrease of fluorescent lifetime of EGFP-Hsc70. **(D)** Lifetime images of HeLa cells expressing EGFP-Hsc70, mCherry-CHIP WT and FlucDM-HaloTag:JF646 taken before stress, during stress and at recovery. Lifetime channel shows the fluorescent lifetime of EGFP-Hsc70 molecules. Phasor plot is a graphical representation of fluorescent lifetime data, where points representing shorter lifetimes cluster to the right-hand side of the 2D space. Phasor trajectory (red line) is determined by connecting clusters representing the autofluorescence signal, donor-only signal and donor with acceptor signal, and enables calculating the FRET efficiency (panels E-G). Scale bar: 15 μm. **(E-G)** FRET efficiency calculated based on the phasor plots of cells expressing EGFP-Hsc70 and mCherry-CHIP WT (E) or mCherry-CHIP K30A (F), or mCherry-CHIP H260Q (G) measured before stress (n = 10) and at stress and recovery (n = 20-24), presented as box plots with half-violin plots with individual points, corresponding to individual cells. Box plots: minimum, first quartile, median, third quartile, and maximum values. Yellow triangle denotes mean. Statistical significance was determined using a one-way ANOVA test (P values indicated on graphs).

To this end, we co-transfected HeLa cells with EGFP-Hsc70 (donor), mCherry-CHIP (acceptor), and FlucDM-HaloTag, stained with live-cell-permeable Janelia Fluor 646 (JF646) dye. This allowed us to observe the aggregation of the FlucDM reporter, and subsequent measurement of FLIM-FRET between Hsp70 and CHIP (Fig 1C, SI Appendix, Fig. S1B). We measured the FLIM-FRET signal at three timepoints: (i) before stress, (ii) after 2 hours of heat stress at 43 °C, and (iii) after recovering the cells from stress for additional 2 hours at 37 °C (Fig. 1B).

We observed dynamic changes in interactions between WT CHIP and Hsc70 across these three FLIM-FRET measurements. This manifested as a change in donor EGFP-Hsc70 fluorescence lifetime recorded on lifetime channels and graphically represented as respective phasor plots, used to calculate FRET efficiencies (Fig. 1D, E). FRET measured in stress was elevated compared to the initial measurement before stress, suggesting formation of CHIP-Hsc70 complexes. The strongest FRET signal was localized in areas where the FlucDM reporter was highly abundant, suggesting that the majority of these interactions take place on, or in the close proximity, of the aggregated substrate (SI Appendix, Fig. S2A-C). In cells subjected to recovery, the FRET signal decreased, suggesting dissociation of Hsp70-CHIP complexes (Fig. 1E). The FRET signal measured at the recovery time point was below the initial FRET measured before stress, suggesting diminished interactions between Hsp70 and CHIP after the stress recovery (Fig. 1E).

As a control in our FLIM-FRET setup, we tested CHIP K30A mutant deficient in Hsc70 binding due to the mutation in TPR domain (Fig. 1F, SI Appendix Fig. S1C) (26). The initial FRET signal measured before stress was significantly lower than for WT CHIP, confirming that the interaction with Hsc70 is abrogated (Fig. 1F). The signal was elevated during stress, albeit to a lower degree than for WT CHIP. The rise in FRET between Hsc70-CHIP K30A during stress may stem from the fact that CHIP has an intrinsic chaperone activity (27), and both Hsc70 and CHIP K30A localize on misfolded FlucDM, staying in close proximity, but without forming a complex. After stress recovery, FRET signal for Hsc70-CHIP K30A decreased to the levels comparable to the initial values measured before stress (Fig. 1F).

Next, under similar settings, we analyzed the interactions between Hsc70 and CHIP H260Q, a mutant of CHIP carrying a mutation in U-box domain, and therefore deprived of its ubiquitylating activity (Fig. 1G, SI Appendix Fig. S1D) (22). Initial FRET of Hsc70-CHIP H260Q before stress was comparable to initial FRET values measured for WT CHIP. During stress, FRET was strongly elevated to the levels comparable with Hsc70-CHIP WT, suggesting formation of Hsc70-CHIP H260Q complexes upon FlucDM aggregation. Interestingly, FRET remained high during the recovery, suggesting that these complexes remain stable after stress (Fig. 1G).

The live-cell experiments showed dynamic interactions between Hsc70 and WT CHIP at various stages of proteotoxic stress, with the complexes forming upon stress when the aggregates also form, and later dissipating during the recovery. In contrast, non-ubiquitylating CHIP H260Q-Hsc70 complexes remain stable. To analyze if the interactions between Hsc70 and CHIP are maintained due to the persistence of aggregates, we examined the mobility of FlucDM at stress and recovery with FRAP. FRAP analysis of FlucDM aggregates upon Hsc70-CHIP WT overexpression revealed that FlucDM gradually regained mobility during the recovery, consistent with aggregates disassembly (SI Appendix, Fig. S3A, B). In contrast, upon Hsc70-CHIP H260Q overexpression, the aggregates remain immobile throughout the stress and recovery scheme (SI Appendix, Fig. S3C). Based on these observations, we hypothesize that upon WT CHIP overexpression the aggregates are cleared from the cells, possibly through the Hsc70 chaperone activity and ubiquitylation by CHIP, followed by degradation via the UPS. After the aggregates are cleared, Hsc70-CHIP complexes dissociate. Conversely, upon the overexpression of non-ubiquitylating CHIP variant, FlucDM remains aggregated and Hsc70-CHIP H260Q complexes continue to interact with the substrate.

The question that emerged from our FLIM-FRET analysis was if and how the ubiquitylation activity of CHIP triggers the dissociation of Hsc70-CHIP complexes and how it affects substrate recognition by Hsc70. It is well known that CHIP efficiently ubiquitylates both misfolded proteins bound by Hsc70 and Hsc70 itself (22). We hypothesized that ubiquitylation may disturb Hsc70-substrate interactions, and result in dissociation of Hsc70 from aggregates, leading to observed dissipation of Hsc70-CHIP complexes. Such notion was indirectly supported by the high stability of non-ubiquitylating Hsc70-CHIP H260Q complexes during the recovery phase, and the observation that for WT CHIP, FRET signal during the recovery decreased below the initial values measured before stress, hinting at the role of ubiquitylation in Hsc70-substrate interactions. This prompted us to investigate the influence of CHIP on Hsc70 in a more controlled, *in vitro* settings.

### CHIP induces dissociation of Hsc70 from substrate

To investigate how the Hsc70-CHIP complex forms and functions on the substrate in the presence of co-chaperones and enzymes of the ubiquitination cascade, we developed a real-time kinetic approach based on biolayer interferometry (BLI). In our approach, we immobilized urea-unfolded luciferase, a model substrate for Hsc70 on the surface of BLI sensor, and next submerged the sensor in the buffer containing Hsc70, JDPs (DNAJA1), CHIP, UBE1 E1, Ube2D2 E2 (hereafter denoted as the “Complete system”), and activated ubiquitin. Subsequently, the sensor was transferred to the buffer lacking chaperones to follow dissociation. The increase in BLI signal, proportional to the thickness of protein biolayer on the sensor-immobilized unfolded luciferase, allows to track the interactions of the Hsp70 system and CHIP with the substrate in real time (Fig. 2A).

**Figure 2.**
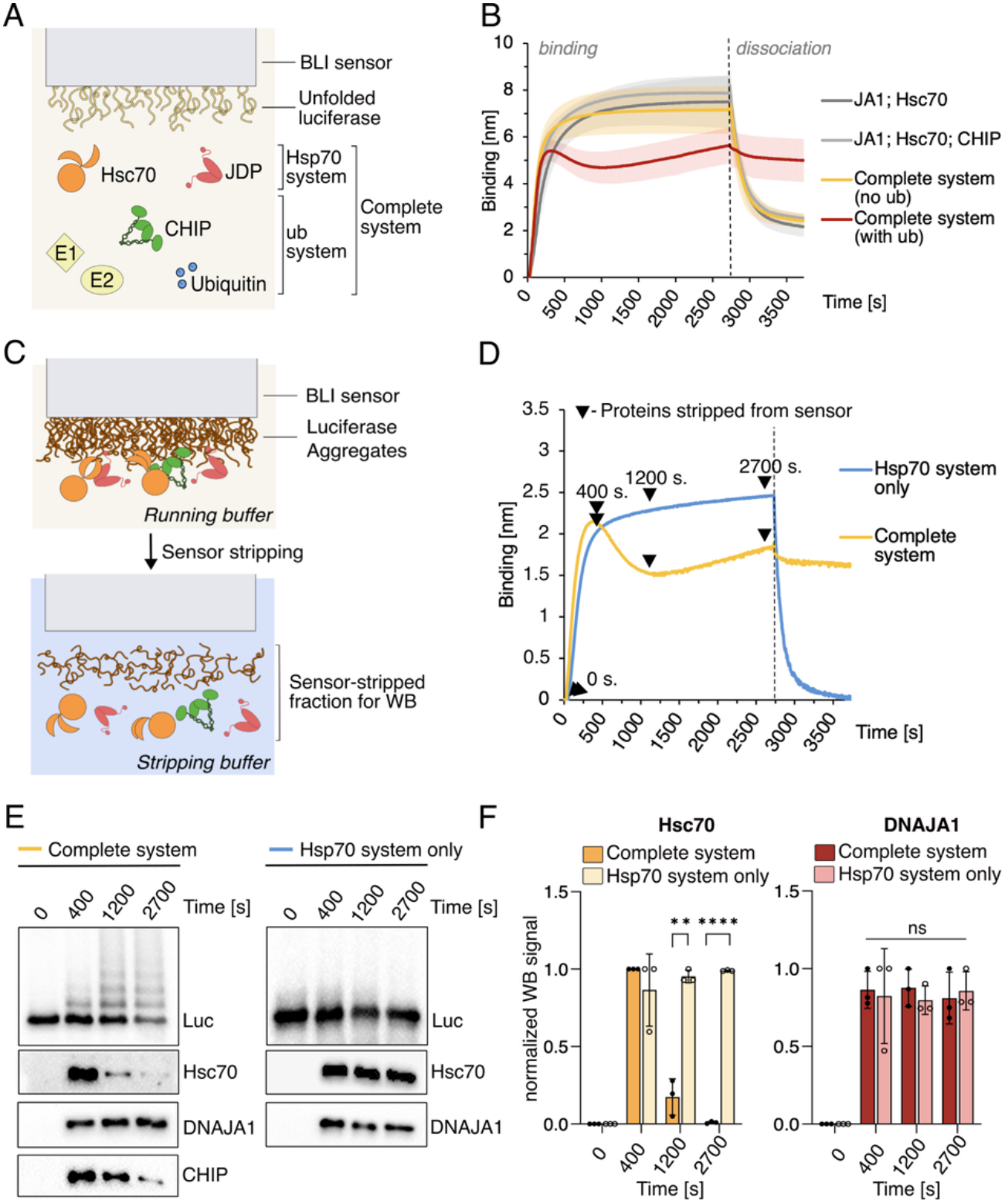
*In vitro* analysis of Hsp70-CHIP complex assembly on the substrate. **(A)** Schematic of BLI real-time chaperone binding assay. **(B)** Binding of the chaperones to urea-unfolded luciferase immobilized on BLI sensor. The sensors were incubated with Hsp70 system alone (2 μM Hsc70, 1 μM DNAJA1), Hsp70 system with CHIP (1 μM), or Complete system (2 μM Hsc70, 1 μM DNAJA1, 1 μM CHIP, 100 nM E1, 1 μM UBE2D2 E2) with/ without ubiquitin (100 μM). Binding curves represent the mean of at least three replicates, with shades indicating SD. **(C)** The experimental scheme for BLI sensor stripping. **(D)** Binding of chaperones to sensor covered with thermally-aggregated luciferase (protein concentrations as in B; Hsp105 (0,2 μM) was additionally present). Arrows indicate time-points at which the sensors were stripped to analyze protein complexes composition by immunoblotting. The representative BLI experiment of at least three independent repeats is shown. **(E)** Sensor-stripped fractions from selected time-points of BLI experiment, as described in C,D. The samples were resolved by SDS-PAGE and immunoblotted with anti-luciferase, anti-Hsc70, anti-DNAJA1, and anti-CHIP antibodies as indicated. **(F)** Quantification of the amounts of sensor-bound Hsc70 and DNAJA1 from immunoblots presented in E. Experiments presented in panel E, F were repeated 3 times. The signal from the immunoblot analysis was quantified and analyzed with ImageJ software. Statistical significance was determined using a one-way ANOVA test (**P ≤ 0,01, *** P ≤ 0.001, ns-non significant).

Binding of the Complete system (Hsc70, DNAJA1, CHIP, E1, E2) together with activated ubiquitin to sensor-immobilized unfolded luciferase resulted in a unique, “wave-shaped” BLI binding signal pattern (Fig. 2B). The wave-shaped pattern showed an initial increase in signal to approximately 5 nm, followed by a decrease of nearly 1 nm, and a subsequent gradual increase in binding (Fig. 2B). Such BLI response suggests complex chaperone interactions with sensor-immobilized unfolded luciferase, with some proteins dissociating from the sensor between 500 – 1000 seconds after initial binding. Notably, we did not observe reduction in signal during dissociation step (when the sensor was transferred to buffer without chaperones), suggesting formation of exceptionally stable complexes on sensor-immobilized luciferase (Fig. 2B).

In contrast, presence of Hsc70 and DNAJA1 only resulted in gradual signal increase and saturation and stabilization at approx. 7 nm which reflects the binding of Hsp70 system to unfolded substrate (Fig. 2B). No decrease in response during the binding phase characteristic for Complete system with ubiquitin was observed. Addition of CHIP alone to the Hsp70 system, or CHIP together with E1 and E2 enzymes but without ubiquitin also resulted in saturating binding (Fig. 2B). Additionally, in all controls without activated ubiquitin, we observed a continuous signal decrease at the dissociation step, suggesting that no stable conjugates or complexes were formed on sensor-immobilized luciferase (Fig. 2B). We also did not observe a distinctive, wave-shaped BLI binding response of individual components of the reaction (DNAJA1 alone, CHIP alone, CHIP with DNAJA1) (SI Appendix, Fig. S4A). The wave-shaped binding pattern for the Complete system was not dependent on the class of JDPs, as it was observed for a member of class B JDPs-DNAJB4 as well as another member of class A JDPs, DNAJA2 (SI Appendix, Fig. S4B). We also tested another cytosolic paralog of Hsp70, HSPA1A, a heat-shock inducible Hsp70, which also collaborates with CHIP. Replacing Hsc70 with HSPA1A in the Complete system again resulted in a wave-shaped BLI response when ubiquitin was present, while the absence of ubiquitin resulted in saturated binding (SI Appendix, Fig. S4C). Together, this suggests that the wave-shaped binding pattern occurs irrespective of tested JDPs and Hsp70 paralogs but is dependent on the presence of the Complete system with activated ubiquitin.

Interestingly, we did not observe the wave-shaped BLI binding pattern for Hsc70 with the deletion of EEVD motif, suggesting that the unique response is dependent on the EEVD mediated interaction between Hsc70 and CHIP (SI Appendix, Fig. S4D). Binding response in reaction containing the Complete system with Hsc70ΔEEVD and ubiquitin resulted in saturating binding, and was comparable to binding in the absence of activated ubiquitin (SI Appendix, Fig. S4D). This suggests that CHIP interaction with Hsc70 is necessary to observe the unique, wave-shaped BLI binding pattern.

We then asked if ubiquitylation, in addition to CHIP binding, is necessary for the unique, wave-shaped binding pattern to occur. To this end we employed two variants of CHIP: a non-ubiquitylating CHIP H260Q, and non-interacting with Hsc70 CHIP K30A. The characteristic wave-shaped binding pattern was not observed either for CHIP H260Q, or for the CHIP K30A, confirming that both CHIP binding and ubiquitylation activity are required to induce the unique BLI response (SI Appendix, Fig. S4E). Notably, for both CHIP variants but not for WT CHIP we observed a reduction in BLI signal during the dissociation step, which suggests that exceptionally stable complexes formed in the presence of the Complete system with ubiquitin may represent the ubiquitylation of the substrate on the sensor. This notion also is in line with previously published data, which demonstrated that CHIP can ubiquitylate a substrate immobilized directly on a BLI sensor (28).

The wave-shaped BLI binding pattern prompted us to investigate the composition of multiprotein complexes bound to sensor-immobilized luciferase at various steps of the reaction. To achieve this, we slightly change the experimental scheme and immobilized thermally-destabilized luciferase on the sensor, which leads to the formation of large luciferase aggregates on the sensor surface (29). This allowed us to quantitatively analyze the composition of multiprotein complexes bound to the sensor by stripping proteins from the sensor and western blot analysis (Fig. 2C). Importantly, since the thermally aggregated luciferase is not covalently attached to the sensor, this approach also allowed to analyze the status of luciferase stripped from the sensor. The BLI signal of chaperones binding to luciferase aggregates saturated at approx. 2,5 nm (Fig. 2D). Despite lower signal, we confirmed that the unique wave-shaped BLI response, with a characteristic drop in binding, was observed for the Complete system with activated ubiquitin, suggesting the formation of similar protein complexes as observed previously with unfolded luciferase (Fig. 2D).

To track the composition of proteins bound to the sensor, we stripped the proteins from the sensor at three characteristic steps of the reaction: (i) at the initial maximum response point (at 400 s.), (ii) at the minimum point reached after drop in response (at 1200 s.), and (iii) in the end of the BLI association step, when the signal gradually increases again (at 2700 s.) (Fig. 2D). As a control, similar sensor stripping scheme was performed for the reaction with the Hsp70 system alone (Hsc70, DNAJA1, Hsp105). Additionally, aggregated luciferase was stripped from the sensors before addition of chaperones (time 0).

Western blot (WB) analysis of the sensor-stripped fractions revealed gradual ubiquitylation of luciferase forming the aggregates on the sensor in the reaction containing the Complete system and activated ubiquitin, suggesting that the complexes of Hsp70 system and CHIP recognize and ubiquitylate the substrate (Fig. 2E). Luciferase ubiquitylation revealed by WB corresponds with a gradual increase in BLI response suggesting that the ubiquitylation efficiency can be directly monitored by our BLI approach. Again, we noted distinct dissociation patterns for the Complete system and the Hsp70 system alone (Fig. 2D). The dissociation was complete when the Hsp70 system alone was present. When CHIP with activated ubiquitin were included, the signal remained high and constant during the dissociation step, consistent with the formation of layer of ubiquitin attached to luciferase aggregates (Fig. 2D, E).

We next focused on the composition of the multiprotein complexes bound to luciferase aggregates to investigate the cause of the unique, wave-shaped binding response. The binding level of DNAJA1 remained similar throughout the reaction, and it was not influenced by the presence or absence of CHIP with activated ubiquitin (Fig. 2E, F). Interestingly, we observed a striking drop in the amount of Hsc70 bound to sensor-immobilized luciferase aggregates when CHIP and ubiquitin were included in the reaction. The reduction in the amount of Hsc70 corresponded with the observed decrease in the BLI signal between 400 s. and 1200 s., suggesting that ubiquitylating CHIP induces dissociation of Hsc70 from its substrate. In the control reaction, where the Hsp70 system only was present, the BLI signal saturated and Hsc70 level remained constant throughout the remaining binding phase (Fig 2D, E, F). We also analyzed the status of the chaperones in solution in which the sensor was incubated. This revealed a significant ubiquitylation of Hsc70 molecules when ubiquitylating CHIP was present (SI Appendix, Fig. S4F-H), suggesting that Hsc70 is ubiquitylated in parallel to the substrate and its ubiquitylation may result in dissociation from the sensor.

Together, our results demonstrated that following the assembly of the Hsp70 system and CHIP on the substrate, subsequent ubiquitylation activity of CHIP results in Hsc70 dissociation from the substrate. This is marked by the characteristic “wave-shaped” BLI response pattern, with the signal decrease corresponding to the decrease of Hsc70 level bound to sensor-immobilized non-native luciferase, and subsequent gradual increase in BLI response corresponding to luciferase ubiquitylation. In parallel, we observed ubiquitylation of the Hsc70, prompting a hypothesis that ubiquitylation by CHIP hampers Hsc70-substrate interactions.

### Ubiquitylation of both the substrate and the Hsc70 hampers substrate recognition by Hsc70

We subsequently sought to determine whether the inhibition of Hsc70-substrate interactions is driven by ubiquitylation of the substrate, ubiquitylation of the Hsc70, or both.

To investigate the influence of substrate ubiquitylation on Hsc70 binding, we first incubated BLI sensor with luciferase aggregates in the solution with the Complete system and activated ubiquitin (initial incubation step), then performed thorough sensor wash. During this step, the chaperones dissociate but the ubiquitylated luciferase in aggregates remains bound to the sensor. Next, this sensor was incubated with Hsp70 system alone to track chaperone binding (Fig. 3A). As a control, a sensor covered with luciferase aggregates was preincubated in the solution with Hsp70 system alone, washed, and submerged in the solution with the fresh Hsp70 system again. Using this experimental approach we observed a markedly lower binding of the Hsp70 system to the sensor with ubiquitylated luciferase aggregates compared to the non-ubiquitylated aggregates (Fig. 3B). Next, we stripped proteins from both sensors and analyzed the levels of substrate-bound Hsc70 and DNAJA1. We observed nearly no binding of Hsc70 to ubiquitylated aggregates compared to non-ubiquitylated control (Fig. 3C), confirming BLI response data (Fig. 3B). Ubiquitylated substrate affected the binding of Hsc70, while DNAJA1 similarly interacted with both non-ubiquitylated and ubiquitylated substrate. These observations suggest that substrate ubiquitylation by CHIP restricts its recognition by the Hsc70.

**Figure 3.**
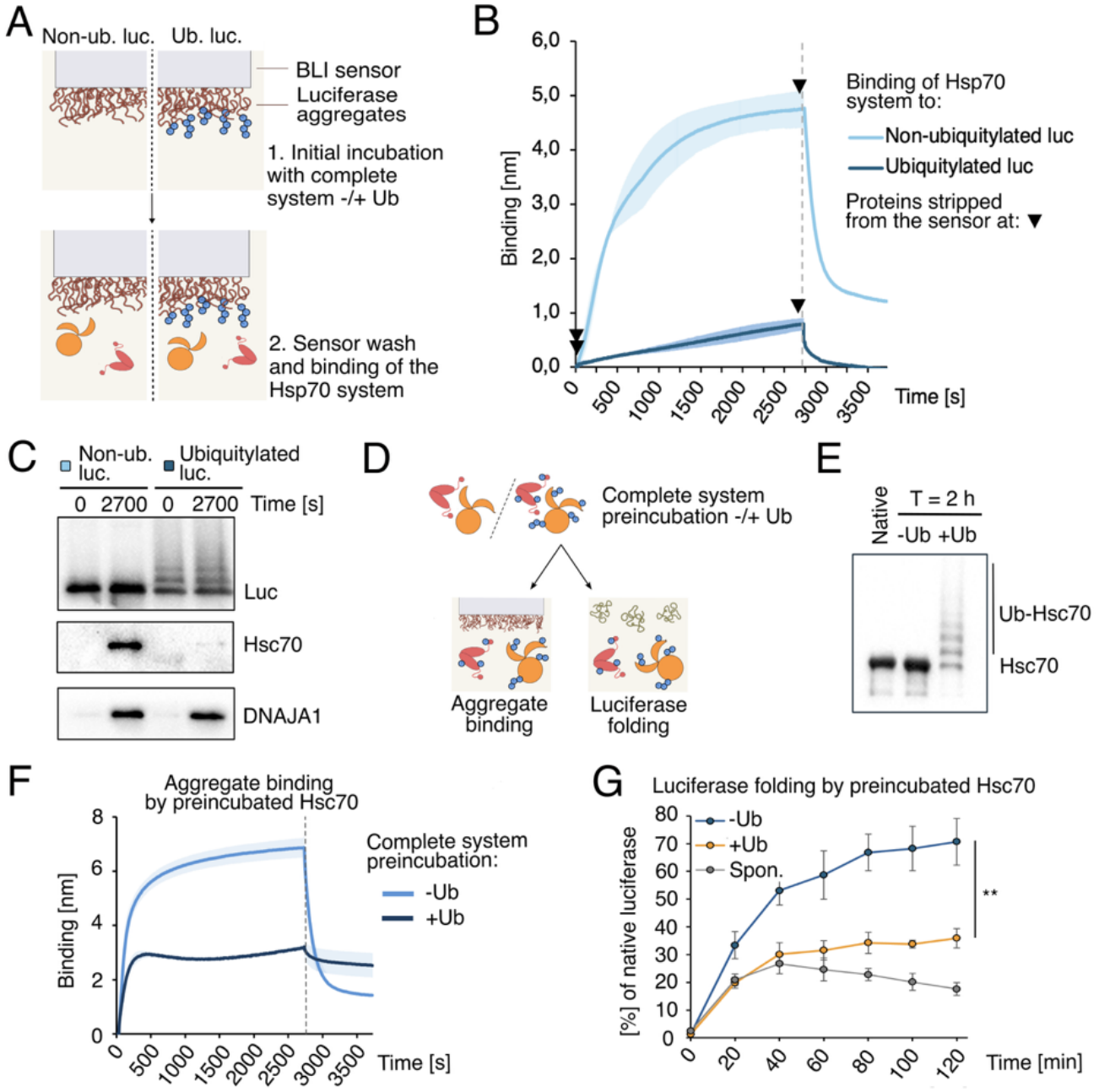
Ubiquitylation of the substrate and ubiquitylation of Hsp70 by CHIP hampers client recognition and refolding activity of Hsp70. **(A)** Schematic of substrate initial ubiquitylation experiment. **(B)** Binding of Hsp70 system to non- / ubiquitylated luciferase aggregates on BLI sensor. The concentrations of chaperones: 2 μM Hsc70, 1μM DNAJA1, 0,2 μM Hsp105. Arrows indicate time-points at which the sensors were stripped for immunoblotting. The representative BLI experiment of at least three independent repeats is shown. **(C)** Sensor-stripped fractions shown in B were resolved by SDS-PAGE and immunoblotted with anti-luciferase, anti-Hsc70 and anti-DNAJA1 antibodies as indicated. **(D)** Scheme of chaperones initial ubiquitylation experiment followed by BLI or luciferase folding. **(E)** Western blot of preincubated Hsc70. The chaperones (2 μM Hsc70, 1 μM DNAJA1) were initially incubated for 2 hours with CHIP and ubiquitin system (1μM CHIP, 100 nM E1 and 1 μM UBE2D2 E2 with or without 100 μM ubiquitin). Samples were resolved by SDS-PAGE and immunoblotted with anti-Hsc70 antibodies. **(F)** Binding of ubiquitylated or non-ubiquitylated Hsp70 to BLI sensor covered with urea-unfolded luciferase. The chaperone concentrations as in E. Binding curves represent the mean of at least three replicates, with shades indicating SD. **(G)** Luciferase folding by Hsc70, with the chaperone preincubated with/ without ubiquitin as depicted in D. Luciferase was unfolded by 6 M guanidinium chloride. The concentration of chaperones as in E. The folding was performed in the additional presence of 0,2 μM Hsp105. Grey line (Spon.) represents spontaneous folding. All experiments were repeated at least 3 times, and data represent mean ± SD. Statistical significance was determined using an unpaired t-test (\*\**P* < 0,0001).

Next, we investigated how Hsc70 ubiquitylation affects its ability to bind the substrate. To this end, we first ubiquitylated Hsc70 by incubating the chaperone with CHIP and the ub system (E1, E2) with ubiquitin (as a control, the chaperones were incubated in the same conditions, but without the addition of ubiquitin), and then we used such ubiquitylated Hsc70 in BLI experiments (Fig. 3D). Such procedure resulted in potent Hsc70 ubiquitylation, as revealed by western blot (Fig. 3E). Next, we added these chaperones to sensor-immobilized urea-unfolded luciferase. We observed that binding of the ubiquitylated Hsc70 is strongly reduced compared to the binding of non-ubiquitylated Hsc70 (Fig. 3F). Conversely, similar initial incubation of Hsc70ΔEEVD does not result in its ubiquitylation, suggesting that ubiquitylation of Hsc70 chaperone only occurs upon its interactions with CHIP (SI Appendix, Fig. S5A). Accordingly, incubation of Hsc70ΔEEVD with ub system and ubiquitin does not affect binding of the chaperone to urea-unfolded luciferase (SI Appendix, Fig. S5B). These data suggest that ubiquitylated form of Hsc70 loses the ability to effectively interact with its substrate.

Given the reduced substrate binding by ubiquitylated Hsc70, we hypothesized that other Hsc70 activities, such as polypeptide folding, may also be influenced by Hsc70 ubiquitylation. To address this, we initially incubated Hsc70 system with CHIP and the ub system with/without ubiquitin as previously, and then added chaperones to unfolded, non-aggregated luciferase (6). Luciferase folding was monitored by the gradual increase in its enzymatic activity over time. We observed a significantly reduced rate of folding of unfolded luciferase incubated with ubiquitylated Hsc70, compared to the non-ubiquitylated chaperone (Fig. 3G). On the other hand, initial incubation of Hsc70ΔEEVD with Complete system and ubiquitin did not affect Hsc70 ability to fold luciferase, which corroborates our Hsc70ΔEEVD BLI binding result (SI Appendix, Fig. S5C).

Collectively, our data show that both ubiquitylation of the substrate and ubiquitylation of Hsc70 itself by CHIP, inhibit Hsc70-substrate interactions. Along with the decreased client recognition, the Hsc70 refolding activity is also abrogated.

### Ubiquitylation by CHIP induces dissociation of Hsc70 from its native substrate-aggregated p53

Next, we set out to determine whether similar interaction patterns as in the case of destabilized and aggregated luciferase will be observed with a native substrate of Hsc70 and CHIP, p53.

p53 protein, a key human tumor suppressor, is a known substrate of the Hsp70 system and CHIP (30). p53 is conformationally unstable, and Hsp70 constantly stabilizes and controls its conformation (31). Cellular levels of p53 are also tightly controlled through ubiquitylation and degradation, mainly by E3 ubiquitin ligase Mdm2 and CHIP (32, 33). Mutations in the DNA-binding domain (DBD) of p53, known as „hotspots”, destabilize p53 structure, and cause p53 aggregation at body temperature. Such hotspot p53 DBD mutants account for ∼40% of cancer-associated p53 mutations (34).

To evaluate interactions between Hsc70, CHIP and a destabilized p53 variant, we purified the DNA binding domain (DBD) of the hotspot p53 mutant R249S, which is known to spontaneously form amorphous aggregates at physiological temperature, which are recognized as substrates by the Hsp70 system (34). Using dynamic light scattering (DLS) we confirmed that p53 DBD R249S forms large aggregates ( >1000 nm hydrodynamic radius) when incubated at 37 °C (SI Appendix, Fig. S6A). To investigate binding of Hsc70 and CHIP to p53, we aggregated p53 DBD R249S directly on Ni-NTA BLI sensor (Fig. 4A) by initial immobilization of His-p53 DBD R249S to the BLI sensor (anchoring p53 layer), and then incubation of the sensor in soluble p53 DBD R249S at 37 °C. Such treatment resulted in the formation of p53 DBD aggregates on the sensor, which manifested as an increase in BLI signal to approx. 22 nm (SI Appendix, Fig. S6B).

**Figure 4.**
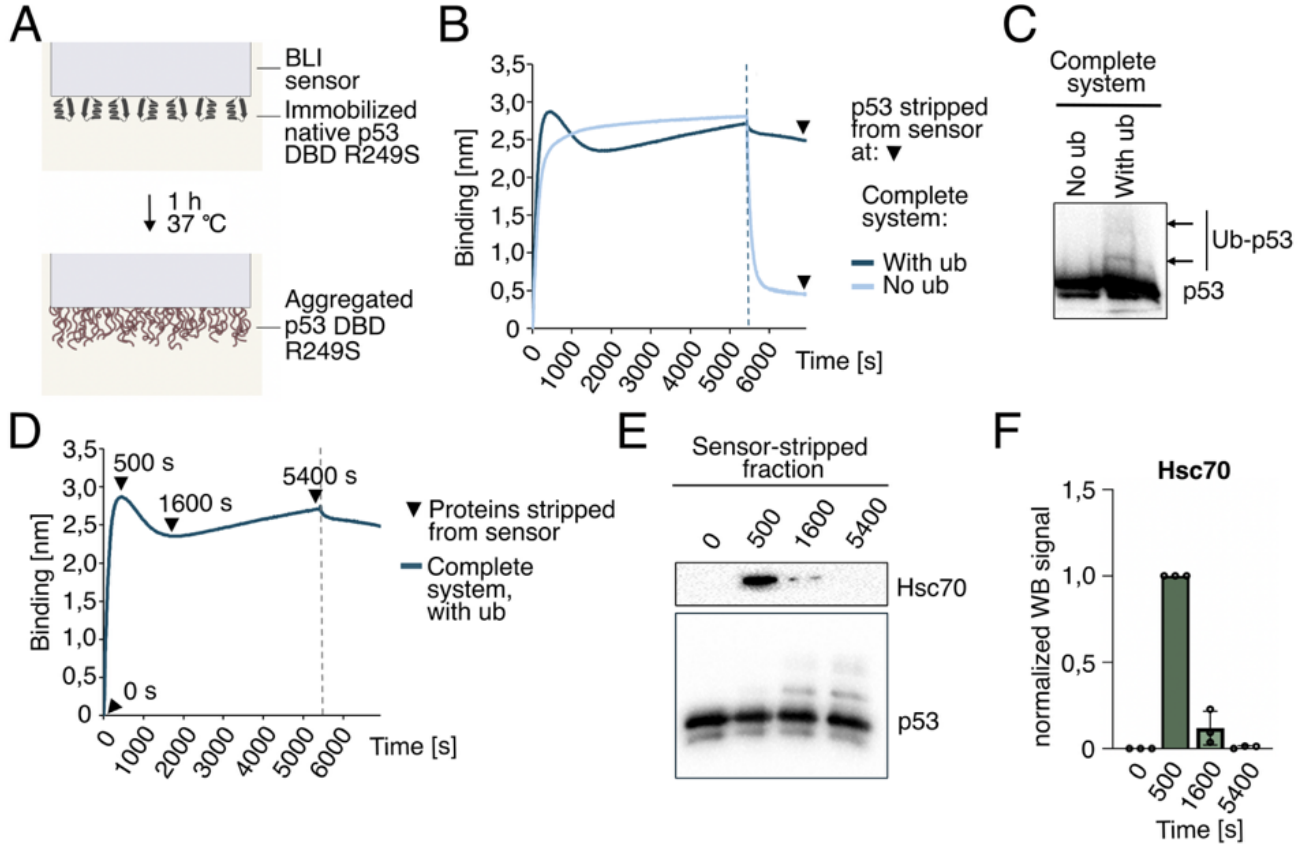
Analysis of CHIP-Hsp70 interactions on aggregated p53 DBD mutant. **(A)** Scheme of p53 DBD R249S immobilization and on-sensor aggregation. **(B)** BLI binding kinetics for the Hsp70 system and CHIP (with/ without ubiquitin (100 μM)) to p53 DBD R249S aggregated on BLI sensor. Chaperones concentrations used: 2 μM Hsc70, 1 μM DNAJA1, 1 μM CHIP with 100 nM E1 and 1 μM UBE2D2 E2. The representative BLI experiment of at least three independent repeats is shown. Arrows indicate time-point in which the sensors were stripped for immunoblotting. **(C)** Sensors from B were stripped in the end of BLI run (at 7200 s.). Sensor-stripped samples were resolved by SDS-PAGE and immunoblotted with anti-p53 antibodies. Arrows indicate ubiquitylated p53 DBD R249S forms. **(D)** Representative BLI binding assay to sensor with aggregated p53 DBD R249S with the Complete system with ubiquitin. Chaperones concentrations used as in A. Arrows indicate time-point at which the sensors were stripped for immunoblotting. **(E)** Sensor-stripped fractions as indicated in panel D. Sensor-stripped samples were resolved by SDS-PAGE and immunoblotted with anti-p53 and anti-Hsc70 antibodies as indicated. **(F)** Quantification of the amounts of sensor-bound Hsc70 from immunoblots presented in E. Experiments presented in panel D, E were repeated 3 times, and the representative image is shown. The signal from the immunoblot analysis was quantified and analyzed with ImageJ software.

BLI binding curves for the Complete system in the presence of ubiquitylating CHIP and p53 DBD R249S on the sensor were similar to those observed for luciferase, with an initial binding, followed by a decrease in response, and secondary gradual signal increase, suggesting that observed wave-shaped binding kinetics are likely to be consistent across various aggregated substrates (Fig. 4B). We again observed no decrease of BLI signal at the dissociation step, suggesting formation of ubiquitin conjugates on immobilized p53 (Fig. 4B). Indeed, sensor stripping at the end of BLI experiment revealed ubiquitylated p53 forms, confirming that CHIP recognizes and ubiquitylates aggregated p53 (Fig. 4C). The wave-shaped BLI binding pattern was not observed in the reaction performed with the Complete system, but without ubiquitin (Fig. 4B). Thus, our BLI binding data for aggregated p53 are in agreement with experiments performed for aggregated luciferase, demonstrating similar binding kinetics regardless of the substrate immobilized on the sensor.

Next, we stripped proteins from the sensor at three characteristic time-points (at initial peak- 500 s., signal drop- 1600 s., end of the binding phase- 5400 s.; we also stripped aggregated p53 DBD R249S from the sensor at t = 0 s., before chaperones addition). Subsequently, we analyzed sensor-stripped fractions by western blotting (Fig. 4D, E). Similarly as for luciferase aggregates, we observed p53 ubiquitylation and lack of Hsc70 binding to aggregated p53 in the later stages of reaction in the presence of ubiquitylating CHIP (Fig. 4E, F). This suggests that CHIP hampers binding of Hsc70 across a range of aggregated substrates.

### CHIP inhibits the refolding and disaggregation of Hsc70 substrates

Based on our kinetic BLI experiments which demonstrate CHIP-induced dissociation of Hsc70 from the substrate, we hypothesized that the presence of ubiquitylating CHIP would inhibit the Hsc70-dependent substrate folding. To address this, we prepared non-native luciferase by mixing it with 6 M guanidinium chloride (GdmCl), followed by incubation at 30 °C (herein denoted GdmCl-treated luciferase) (Fig. 5A). Such luciferase denatures, loses its enzymatic activity and aggregates into larger species as evidenced by DLS, albeit remains in the soluble fraction after sedimentation (SI Appendix, Fig. S7A-C).

**Figure 5.**
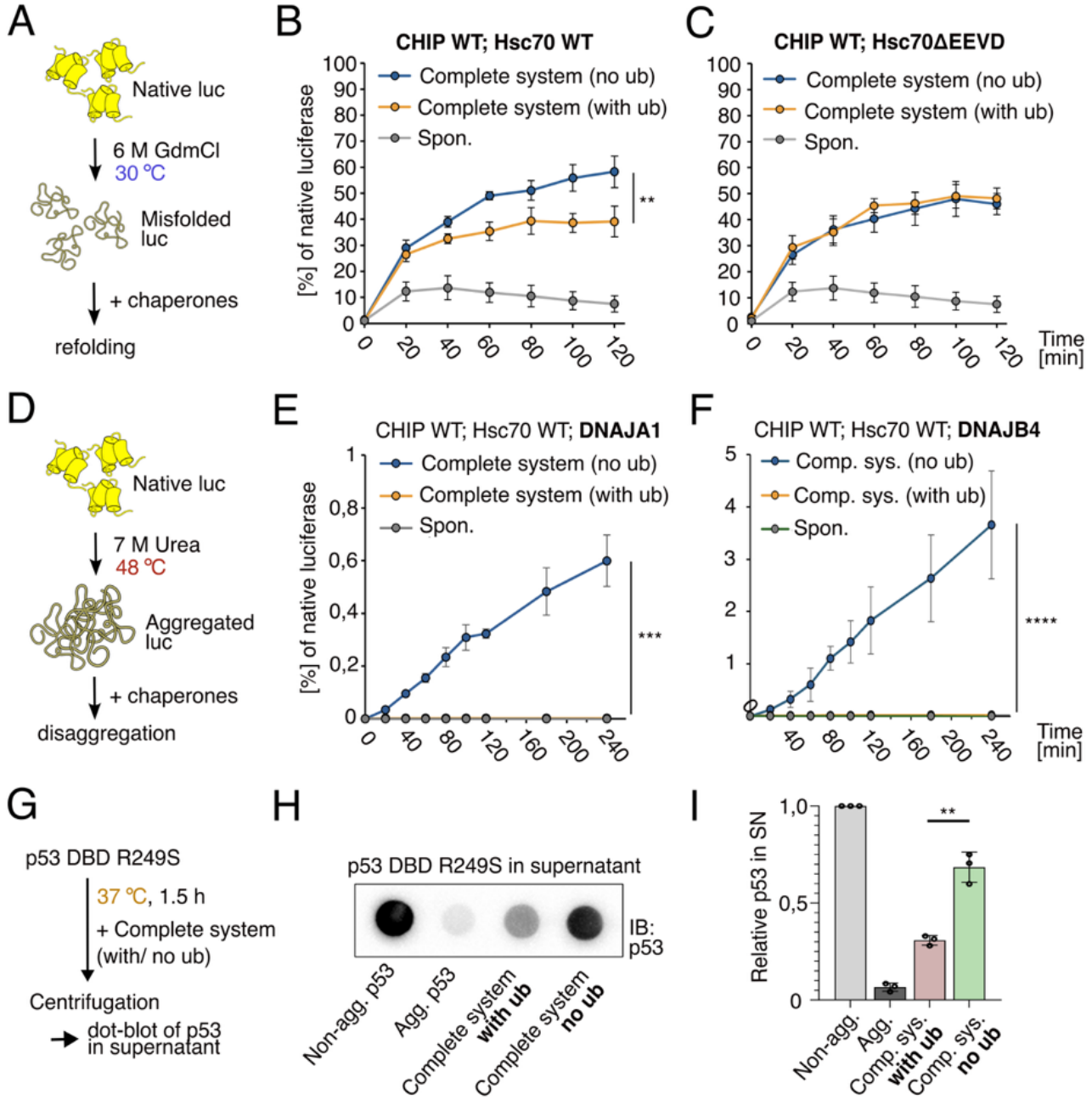
CHIP inhibits folding of misfolded proteins and disaggregation of amorphous aggregates by the Hsp70. **(A)** Scheme of the preparation of GdmCl-treated luciferase for folding assay. **(B)** Folding of GdmCl-treated luciferase in the presence of Complete system (with or without ubiquitin). The chaperones (2 μM Hsc70, 1 μM DNAJA1, 0,2 μM Hsp105) with CHIP (1 μM) and ub system (100 nM E1 and 1 μM UBE2D2 E2) with/ without activated ubiquitin (100 μM) were added to GdmCl-treated luciferase. Spontaneous (Spon.) luciferase folding was measured by injecting GdmCl-treated luciferase to reaction buffer without the addition of other proteins. All experiments were repeated at least 3 times, and data represent mean ± SD. Statistical significance was determined using an unpaired t-test (\*\**P* < 0,01). **(C)** Folding of GdmCl-treated luciferase in the presence of Hsp70ΔEEVD variant in Complete system. All proteins were used at concentrations as described in A. **(D)** Scheme of the preparation of thermal luciferase aggregates for disaggregation reaction. **(E)** Disaggregation of thermally-destabilized luciferase in the presence of the Complete system (with or without ubiquitin). The proteins were used at concentrations as in B. All experiments were repeated at least 3 times, and data represent mean ± SD. Statistical significance was determined using an unpaired t-test (\*\*\**P* < 0,001; compared to Complete system with ub). **(F)** Disaggregation of thermally-destabilized luciferase in the presence of the Complete system (with or without ubiquitin). DNAJB4 (1 μM) was used instead of DNAJA1. Other protein concentrations as in B. All experiments were repeated at least 3 times, and data represent mean ± SD. Statistical significance was determined using an unpaired t-test (\*\*\*\**P* < 0,0001; compared to Complete system with ub). **(G)** Experimental scheme of p53 DBD R249S aggregation protection and centrifugation for dot-blot analysis. The Hsp70 system (4 μM Hsc70, 2 μM DNAJA1) was incubated with CHIP (4 μM) and ub system (100 nM E1 and 1 μM UBE2D2 E2) with/ without activated ubiquitin (100 μM) for 2 h at 30 °C. Next, p53 DBD R249S (2 μM) was added, and the reaction was incubated for 1,5 h at 37 °C, followed by centrifugation and dot-blot analysis of the supernatant fraction. **(H)** Dot-blot of supernatant fractions following experiment presented in G. Protein concentrations as in G. Dot-blot was immunoblotted using anti-p53 antibodies. **(I)** Quantification of p53 signal intensity from dot-blot presented in H. Experiments were repeated at least 3 times, and data represent mean ± SD. Statistical significance was determined using an unpaired t-test (\*\**P* < 0,01). SN-supernatant.

To investigate the influence of ubiquitylating CHIP on luciferase folding by Hsc70, we added the Hsp70 system (Hsc70, DNAJA1, Hsp105) to GdmCl-treated luciferase and then immediately added CHIP with the ubiquitylation system (with or without ubiquitin). Consistent with our hypothesis, we observed a significant inhibition of luciferase folding when ubiquitylating CHIP was present in the reaction, compared to the reaction without ubiquitin (Fig. 5B). Of note, the initial folding rates were similar for both reactions; the rate was inhibited at the later phase of the reaction with ubiquitylating CHIP, consistent with continuous ubiquitylation of the substrate.

In line with our results demonstrating that CHIP requires the EEVD motif of Hsc70 to efficiently ubiquitylate substrates and Hsc70, the folding rate of GdmCl-treated luciferase was not affected by CHIP and ubiquitin in the presence of the Hsc70ΔEEVD mutant (Fig. 5C). Similarly, the rate of luciferase folding was also not inhibited in the presence of CHIP K30A, a variant non-interacting with Hsc70, corroborating that the Hsp70 system inhibition occurs when CHIP binds to Hsc70 (SI Appendix, Fig. S7D).

Substrate folding from the misfolded state is achieved by the cycles of client binding and release by Hsc70, which stabilizes folding intermediates, prevents their fall into kinetic traps and thus allows their folding into the native conformation (35). However, in the case of substrates forming large amorphous aggregates, the folding is preceded by disaggregation step which involves concerted actions of JDPs, Hsc70 and NEFs that organize Hsc70 molecules on aggregates (6, 9). Especially class B JDPs play a significant role in this process due to their specific mechanism, mediating Hsc70 clustering on aggregates, which allows to generate entropic pulling forces which disentangle polypeptide chains from the aggregate and allow their subsequent folding (36). We hypothesized that in the case of disaggregation, the presence of ubiquitylating CHIP may completely abrogate the chaperones ability to rescue the substrate due to rapid dissociation of Hsc70 from the client resulting in inability to cluster on the aggregates.

To address this, we subjected luciferase to harsher denaturing conditions to obtain large, amorphous aggregates (herein denoted thermal aggregates), by first denaturing luciferase in 7 M Urea, and then heat-aggregating by incubation at 48 °C (Fig. 5D). Such treatment leads to the formation of enzymatically inactive luciferase species that are insoluble and substantially larger than those GdmCl-treated, as evidenced by sedimentation analysis and DLS (SI Appendix, Fig. S7A, B, C). Refolding of proteins from such aggregates needs to be preceded by disaggregation step that involves Hsc70 clustering, and thus, we predicted that it may be strongly dependent on the ubiquitylation activity of CHIP.

Indeed, addition of the Complete system and ubiquitin to the thermally-aggregated luciferase in the presence of Hsc70, DNAJA1 and Hsp105 NEF resulted in almost complete inability of chaperones to reactivate luciferase (Fig. 5E). Notably, without ubiquitin, the disaggregation reaction in the presence of DNAJA1, a class A JDP, only reached about 0,6% of the native luciferase, which stays in line with our previous results and demonstrates that thermal luciferase aggregates are very difficult for the Hsp70 system with Class A JDP to recover (9). Therefore, we also performed the disaggregation in the presence of DNAJB4, a class B JDP. Here, we observed a disaggregation and refolding reaching about 4% of native luciferase activity in the reaction without ubiquitin, showing that indeed class B JDPs mediate more efficient disaggregation (Fig. 5F). However, addition of the Complete system with ubiquitin again resulted in full inhibition of luciferase disaggregation (Fig. 5F). These observations show that disaggregation of large aggregates is completely inhibited in the presence of ubiquitylating CHIP.

Next, we analyzed the influence of CHIP ubiquitylation activity on stabilization and prevention of aggregation of p53 DBD R249S by the Hsp70 system. To this end, we initially incubated the Hsp70 system (Hsc70, DNAJA1) with CHIP and ubiquitin system (with or without ubiquitin). After the initial incubation step, the chaperones were added to p53 DBD R249S and incubated at 37 °C to destabilize the p53 mutant and promote its aggregation. Following incubation, the reaction mixture was centrifuged, and the supernatant fraction containing soluble p53 was subjected to dot-blot analysis (Fig. 5G). Without the addition of chaperones, the majority of p53 aggregated and precipitated from the supernatant fraction (Fig 5H, I). The presence of the Complete system without ubiquitin stabilized the p53, and majority of the protein remained soluble. We observed significantly less p53 DBD R249S in the supernatant when the ubiquitylated Hsp70 system was present in the reaction, suggesting that ubiquitylated chaperones lost the ability to stabilize p53 DBD mutant (Fig. 5H, I). This observation corroborates our findings obtained for luciferase and show that ubiquitylation by CHIP inhibits the ability of Hsp70 system to recognize and stabilize non-native substrates, including hotspot mutant of p53.

In summary, the ubiquitylating CHIP impairs both protein-folding activity and its ability to prevent aggregation of misfolded protein substrates. While these functions are only partially compromised despite ongoing ubiquitylation of Hsc70 and substrates by CHIP, Hsc70-dependent disaggregation of protein aggregates is completely abolished.

## Discussion

Aberrant proteins pose a significant threat to the cell as they misfold or aggregate and interrupt cellular enzymatic processes. When proteostasis is disrupted, cellular PQC is vital to protect the cell from the toxicity of aberrant proteins. Hsc70 and CHIP are two major components of the cellular PQC that triage non-native proteins for refolding or degradation, but how this decision is governed mechanistically has not been fully understood.

Here, we identified that Hsc70-CHIP mediated triage is a regulated process in which ubiquitylation plays a significant role. We found that upon recognition of a non-native protein by the Hsp70 system, subsequent binding and ubiquitylation by CHIP induces rapid dissociation of Hsc70 from its substrate. This dissociation is triggered by two mechanisms: (i) ubiquitylation of the substrate, which is then no longer effectively recognized by the Hsc70, and (ii) ubiquitylation of the Hsc70 itself, which reduces substrate binding capacity. Consequently, ubiquitylation activity of CHIP leads to reduced substrate processing by the Hsp70 chaperone machinery, including aggregation prevention, protein folding, and disaggregation. We observed the strongest effect of CHIP ubiquitylation activity on Hsc70-dependent disaggregation. Ubiquitylation almost completely compromised the ability of Hsc70 to disaggregate luciferase aggregates, while folding and aggregation prevention were partially inhibited in the presence of ubiquitylating CHIP. The impairment of Hsc70 may thus shift the triage decision toward CHIP-mediated ubiquitylation and substrate degradation instead of disaggregation and refolding.

It was previously suggested that the differences in the cellular concentrations of both Hsc70 and CHIP have a decisive influence on the fate of a damaged protein (21, 37). The cellular concentration of CHIP is approximately 10 times lower than that of Hsc70, and therefore the Hsc70-mediated refolding would be favored. When the refolding is not achieved timely, for example when large protein aggregates cannot be recovered by the Hsp70 system, there is an increased chance for CHIP binding and substrate ubiquitylation (21, 37). Such a mechanism of triage decision prompted the idea of „hopelessly” damaged or aggregated proteins that cannot be effectively refolded, and thus become ubiquitylated and degraded (21, 37). Our data suggest that Hsc70-CHIP mediated triage is not just restricted to differences in chaperones concentrations, but also involves the continuous inhibition of the Hsp70 system by CHIP. For misfolded substrates, ubiquitylation and folding can occur in parallel; consequently, an excess of Hsc70 over CHIP allows folding to proceed despite CHIP-mediated ubiquitylation (Fig. 6). In case of severely damaged proteins such as large aggregates, substrate disaggregation and refolding may fail to be timely achieved by the Hsp70 system due to CHIP activity. Such aggregates require the Hsp70 chaperone system to cluster on the substrate to generate entropic pulling forces that disentangle the aggregate (8, 9). This mechanism may be compromised by fast kinetics of the ubiquitylation process and subsequent inhibition of the Hsc70 (Fig. 6). Based on our data, we propose an expanded model of Hsc70-CHIP-mediated triage in which “hopelessly” damaged substrates are targeted for degradation through the ubiquitylation-driven inhibition of Hsc70 (Fig. 6).

**Figure 6.**
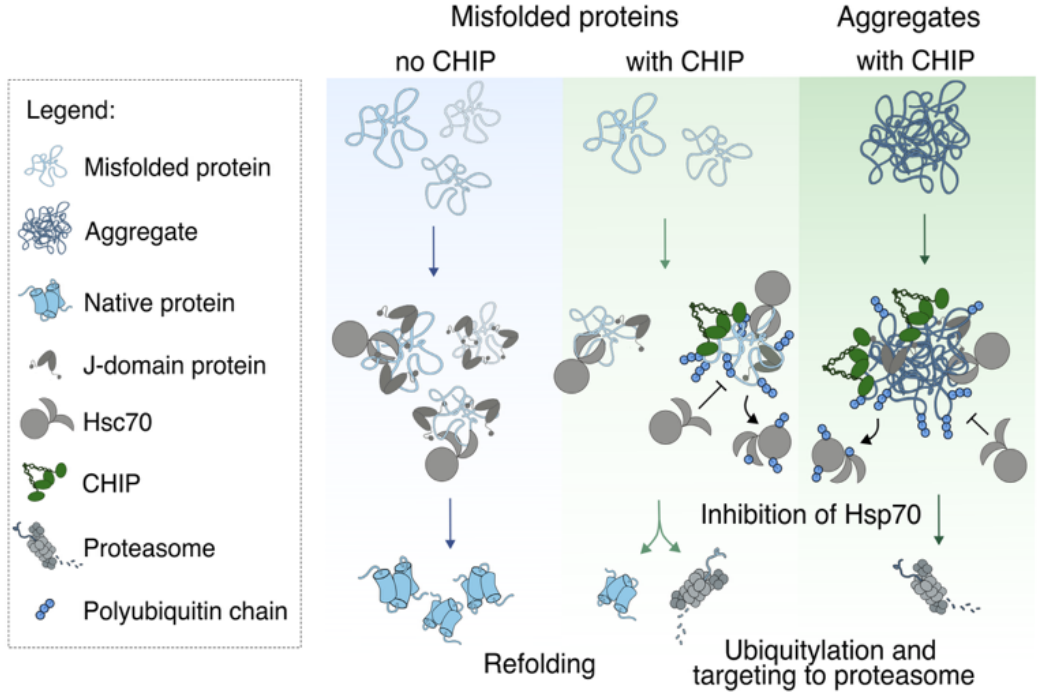
Inhibition of Hsp70-substrate interactions upon CHIP ubiquitylation regulates the triage of non-native proteins. (Blue) Without CHIP, the Hsp70 system binds to misfolded substrates and refolds it to the native conformation. (Light green) Upon CHIP binding, both the misfolded substrate and the Hsc70 are ubiquitylated. Ubiquitylated Hsc70 loses affinity to its substrate, and misfolded substrate becomes decorated with poly-ubiquitin chains which restricts its recognition by the Hsc70, inhibiting the refolding and promoting ubiquitylation and proteasomal degradation of the substrate. (Green) In case of large amorphous-like aggregates which require the Hsp70 system to cluster on the substrate and disaggregate it, ubiquitylation completely hampers the ability of the Hsp70 system to disaggregate and refold the substrate, favoring ubiquitylation over disaggregation and refolding.

Previously, it was demonstrated that CHIP sequentially ubiquitylates aberrant proteins, and upon substrate depletion, the ubiquitylation of Hsp70 is triggered to induce its degradation and stress recovery (22). Our BLI data (Fig. 2D, SI Appendix Fig. S4H) suggest that ubiquitylation of Hsc70 occurs in parallel to ubiquitylation of the misfolded protein substrate. Ubiquitylated Hsc70 loses the affinity to its substrates and dissociates (Fig. 2D), likely due to the steric hindrance that occurs upon ubiquitylation which may result either in disrupted Hsc70-substrate or Hsc70-JDP interactions. We speculate that CHIP in complex with Hsc70 doesn’t ubiquitylate only its target, but unspecifically ubiquitylates nearby proteins, including Hsc70. This way, CHIP activity is divided between protein substrates and Hsc70. Upon substrate depletion, the activity of CHIP shifts to Hsc70 alone, hence the previously observed enhanced ubiquitylation of Hsc70 in the absence of the substrate (22). Such mechanism may ensure that upon ubiquitylation, the Hsp70 system no longer recognizes the substrate, so that cellular energy and resources are not unnecessarily engaged to refold non-native proteins that are predestined to degradation.

We observed a similar disruption in chaperone-substrate interactions for both Hsp70 paralogs, the constitutive Hsc70 and stress inducible HSPA1A (SI Appendix, Fig. S4), even though it was reported that the ubiquitylation pattern of both proteins differ (22, 38). HSPA1A is polyubiquitylated mostly with ubiquitin linkages on lysine residue K48, considered as a signal for proteasomal degradation. Previous report indeed demonstrated its proteasome-dependent degradation (22). On the other hand, only modest proteasome-dependent degradation was reported for Hsc70, which is ubiquitylated with various ubiquitin chains including K11, K33 and K63 linked conjugates (22, 38). These chains are usually associated with non-degradative, regulatory functions (39), though the specific effects of Hsc70 ubiquitylation remain to be determined.

What might be the downstream consequences of Hsc70 ubiquitylation? Recent study identified a strong increase in ubiquitylated pool of Hsc70 in the mouse aging brain (40). The authors attributed the age-related change in ubiquitylated proteome profile to a decline in proteasome activity, an early hallmark of aging brain. CHIP is highly expressed in the brain (26, 37), and it is tempting to speculate that CHIP activity might contribute to the increased ubiquitylation of Hsc70 in this tissue. Hsp70 system is the major disaggregation machinery for disassembly of Parkinson’s associated α-synuclein, Huntingtin, and Alzheimer’s associated tau amyloid fibers (3). Our data show a substantial decrease in Hsc70 disaggregation activity upon ubiquitylation (Fig. 3), which may possibly lead to age-related PQC collapse in the brain and increased susceptibility to neurodegenerative diseases (41).

In addition, ubiquitylation can impair the ability of chaperones to prevent the aggregation of destabilized proteins. Our data show that ubiquitylation hinders Hsc70 from stabilizing cancer-associated mutant of p53, thereby promoting its aggregation at physiological temperature (Fig. 5). Such aggregates often act as nucleation seeds that accelerate further aggregation, and their binding and stabilization by the Hsp70 system protects the cell from aggregates spread and toxicity. Specifically, mutant p53 co-aggregates with WT p53 or other tumor suppressors such as p63 and p73 through the exposed hydrophobic core of the p53 DBD (42). Hsp70 system was shown to be able to maintain native-like fold of p53 DBD mutants (34), therefore the CHIP-induced inhibition of Hsc70 may promote the oncogenic gain-of-function of mutated p53. On the other hand, CHIP is one of the ubiquitin ligases involved in mutant p53 ubiquitylation, which leads to its degradation and prevents the build-up of aggregated p53 in the cell (43). This illustrates the double-edged nature of the chaperone system, where specific chaperoning functions may be either protective or harmful, depending on the cellular context, the mutational status of the substrate, and the balance of interacting co-chaperones.

The negative effects of ubiquitylation on the chaperone’s activity may also be reversible due to the activity of deubiquitylating enzymes (DUBs). This prompts a question, if Hsc70 could be a target for specific DUBs that recycle the chaperone back to its active form? One identified DUB which binds Hsc70 is USP14, a *bona fide* proteasome-bound DUB involved in ubiquitin recycling (44). However, the authors found that USP14 interacts with Hsc70 in a proteasome-independent manner, linking this interactions with endoplasmic reticulum signaling and autophagy, rather than UPS (44). As USP14 functions as a proteasome-associated DUB, and proteasome binding is required for activation of USP14 deubiquitylating activity (45), it is unlikely that USP14 could deubiquitylate Hsc70. Although there are approximately 100 different DUBs in humans that cleave and modify ubiquitin chains attached to substrates (46, 47), to our knowledge, it is not known so far if any DUBs interact specifically with ubiquitylated Hsc70 to recycle the chaperone. Such notion requires further investigation, to comprehensively delineate the cross-talk between the UPS and the Hsp70 system

Further research is needed to address the physiological consequences of Hsc70 ubiquitylation, involvement of DUBs in Hsp70 recycling, and how deregulation of PQC components with aging or proteotoxic stress influence ubiquitylation of aberrant proteins or chaperones. Based on our work, we hypothesize that inhibition of ubiquitylation may be beneficial for the folding and disaggregation activity of the chaperones. Depending on the molecular context of the disease, targeted inhibition of ubiquitylation may promote the efficiency of the chaperones machinery to rescue the substrates, offering a potential therapeutic avenue for restoring proteostasis in aging, neurodegenerative disorders, p53-associated cancers or other proteinopathies.

## Materials and methods

Mammalian expression constructs were used for heat-stress studies, FLIM-FRET and FRAP assays. Construct EGFP-Hsc70 was a gift from Christine Mayr (Addgene plasmid #121161). A construct containing mCherry-CHIP cloned into pcDNA3.0 vector was kindly provided by Dr. Reinhard Dammann. Construct pCl-neo FlucDM-EGFP was a gift from Dr. Franz-Ulrich Hartl (Addgene plasmid #90172). Point mutations were introduced using published protocol (48). Larger modifications were performed via NEBuilder Master Mix (New England Biolabs). Detailed description of constructs generation, primers sequences and transfections procedures are provided in SI Appendix.

HeLa cells (CCL-2; American Type Culture Collection) were cultured at 37 °C under 5% CO_2_ in Dulbecco’s modified Eagle’s medium (DMEM) supplemented with 10% (v/v) fetal bovine serum (FBS) and 100 IU/ml penicillin, 100 μg/ml streptomycin sulfate.

Human CHIP, Hsp70 paralogs, JDPs, NEFs, Ube2D2, Hsp70 substrate proteins and engineered protein variants were recombinantly expressed and purified form *Escherichia coli* BL21(DE3) strain. Ube1 (R&D Biosystems), bovine ubiquitin (Sigma) and recombinant firefly luciferase (Promega) were bought commercially. Detailed description of plasmids and protein purification procedures are provided in SI Appendix.

Fluorescent microscopy and FLIM-FRET assays were performed on Leica Stellaris Falcon 8 system (Leica) using HeLa cells transiently transfected with FlucDM-HaloTag (TMR or Janelia Fluor 646 stained), EGFP-Hsc70, and mCherry-CHIP WT/K30A/H260Q expressing constructs as indicated. FLIM-FRET data were analyzed in Las X Falcon software (Leica), and FRET efficiencies were calculated using a theoretical FRET trajectory using the unquenched donor-only fluorescence cluster (measured at 37 °C and 43 °C), and the autofluorescence background cluster obtained with donor-only expressing cells, and non-transfected cells, respectively. Detailed FLIM-FRET experimental procedure, data curation, and the remaining cell-based methods descriptions are provided in SI Appendix.

Biolayer Interferometry (BLI) assays were performed using BLITz instruments (Sartorius) and Octet Ni-NTA Sensors (Sartorius) at room temperature with 300 rpm shaking. The chaperones concentrations used are provided in figure legends. All reactions with the chaperones were performed with the addition of 5 mM ATP. In all assays involving ubiquitin, the ubiquitin was activated prior to addition into the reaction by incubation with UBE1 E1 and Ube2D2 E2 with ATP. For detailed experimental conditions and data analysis procedures please see SI Appendix. Sensor strippings followed by Western blotting procedures, data quantification and normalization of WB signal, and antibodies used are detailed in SI Appendix.

*In vitro* luciferase folding and disaggregation assays were performed with chemically denatured or thermally aggregated luciferase diluted into folding reactions containing indicated Hsp70, CHIP variant, JDPs, nucleotide exchange factor (Hsp110), UBE1, Ube2D2, with/without activated ubiquitin, and ATP. Luciferase folding was monitored by the recovery of luciferase enzymatic activity over time and expressed relative to native luciferase activity. Detailed procedures descriptions are provided in SI Appendix.

p53 DBD R249S sensor-immobilization, BLI-based assays and p53 aggregation prevention assay are described in detail in SI Appendix.

All quantified experiments were performed with at least three independent replicated. Data are presented as mean ± SD. The statistical tests used to assess statistical significance with obtained p-values are indicated in figures or in figure legends. The statistical significance was assessed using GraphPad Prism 11 software. Detailed descriptions of all experimental conditions and data analysis are provided in SI Appendix.

### Data, Materials, and Software Availability

Raw data are available online at: 10.17632/prrbwjw644.1

All other data are included in the manuscript and/or in SI Appendix.

## Acknowledgments

We would like to thank Dr. Wojciech Pokrzywa for discussions. This work was supported by grants of the Polish National Science Center (NCN) (2025/57/N/NZ1/00479) to F.K., (2024/53/B/NZ1/00632) to K.L, and by the German Research Foundation (DFG, Deutsche Forschungsgemeinschaft) under Germany’s Excellence Strategy-EXC 2033-390677874-RESOLV (to K.F.W.), and WI/2111-6 (to K.F.W.). Confocal laser scanning and SR-SIM microscopy was funded by the German Research Foundation and the State Government of North Rhine-Westphalia (INST 213/840-1 FUGG). The research stay in Konstanze Winklhofer laboratory, Ruhr University Bochum, was supported by EMBO Scientific Exchange Grant (Grant no. 11345) awarded to F.K.

