## Supporting information for "E3 ubiquitin ligase CHIP governs triage of non-native proteins by hampering Hsp70-substrate binding and folding"

Correspondance: Filip Kuś, Krzysztof Liberek
Email: filip.kus@phdstud.ug.edu.pl, krzysztof.liberek@ug.edu.pl


**This PDF file includes:**

Supporting text
Figures S1 to S7

### Materials and methods

#### Mammalian expression plasmids construction

Construct EGFP-Hsc70 was a gift from Christine Mayr (Addgene plasmid #121161).

A construct containing mCherry-CHIP cloned into pcDNA3.0 vector was kindly provided by Dr. Reinhard Dammann. The mCherry-CHIP K30A and H260Q were introduced following a published protocol (45) using sets of primers: AGCTCGCTGAGCAGGGCAATCGTCTGTTCGTGGGCCG (K30A Forward, TGCTCAGCGAGCTCCTGCGCGCTCGGGCTCTTCTCGG (K30A Reverse), and TCGAGGAGCAACTGCAGCGTGTGGGT (H260Q Forward), and TTGCTCCTCGATGTCCTTGCGGTCG (H260Q Reverse).

Construct pCI-neo FlucDM-EGFP was a gift from Dr. Franz-Ulrich Hartl (Addgene plasmid #90172). FlucDM-HaloTag was obtained via the NEBuilder Master Mix (New England Biolabs) with the pair of primers for backbone amplification (first PCR step): TTGGCTGTTTTGGCGGATGAAGCGGCCGCTTCC (forward), and CCTTGTCCTTCTCCGGTACCCACGGCAATCTTTCCGCCCT (reverse); and for HaloTag sequence amplification used as an insert (second PCR step): AGGGCGGAAAGATTGCCGTGGGTACCGGAGAAGGACAAGG (forward), and ACTAAAGGGAAGCGGCCGCTTCATCCGCCAAAACAGCCAA (reverse). First PCR step was performed on a pCI-neo FlucDM-EGFP vector as a template. Second PCR step was performed on pBAD Lon-HaloTag vector as a template (a kind gift from Dr. Igor Konieczny). The assembly was then performed according to manufacturer’s protocol (New England Biolabs; E2621G).

All obtained constructs were sequenced to confirm successful cloning.

#### Cell lines

HeLa cells (CCL-2; American Type Culture Collection) were cultured at 37°C under 5% $CO_2$ in Dulbecco’s modified Eagle’s medium (DMEM) supplemented with 10% (v/v) fetal bovine serum (FBS) and 100 IU/ml penicillin, 100 µg/ml streptomycin sulfate.

#### Transient transfections

HeLa cells were seeded at approximately 40-60% confluency and transfected 24 h after plating. Transient transfections with FlucDM-HaloTag, EGFP-Hsc70 and mCherry-CHIP (WT/K30A/H260Q) were performed using Lipofectamine 3000 reagent (Invitrogen) and following manufacturer’s protocol.

#### *Escherichia coli* strains

E. Coli Mach1 (Invitrogen) strain was used for routine cloning and plasmid isolations.

E.Coli BL21(DE3) (Novagen 69450) strain was used for protein expression. Cells were grown at 37°C in Lysogeny Broth (LB).

#### Bacterial expression plasmids construction

A construct containing UbcH5B (Ube2D2) was a gift from Cynthia Wolberger (Addgene plasmid #60443). The cleavable $His_6$-tagged Ube2D2 was obtained via the NEBuilder Master Mix (New England Biolabs) with the pair of primers for pProex-1 backbone amplification (first PCR step): CTCAGAAGTATGCGATGTAAGGTACCAAGCTTGGCTGTTTTGGC (forward), and TGGATTCTCTTCAGAGCCATGGATCCCATGGCGCCCTGA (reverse); and for Ube2D2 sequence (insert) amplification (second PCR step): FWDTTCAGGGCGCCATGGGATCCATGGCTCTGAAGAGAATCCACAAGG (forward), and AAACAGCCAAGCTTGGTACCTTACATCGCATACTTCTGAGTCC (reverse). After amplification, backbone and insert were assembled according to manufacturer’s protocol.

A gene encoding human CHIP (Stub1), transcript variant 1 was purchased as cDNA ORF clone (Genscript; clone ID: OHu27822) and cloned into pProex-1 vector for *E. coli* expression via NEBuilder Master Mix (New England Biolabs) using pair of primers for pProex-1 backbone amplification: ATGGCTGGGTGGAGGACTACTGAGGTACCAAGCTTGGCTGTTTTGG (forward), and TTCTCCTCCTTGCCCTTCATGGATCCCATGGCGCCCTG (reverse) (first PCR step), and CHIP sequence amplification (insert): TTCAGGGCGCCATGGGATCCATGAAGGGCAAGGAGGAGAAGG (forward), AAACAGCCAAGCTTGGTACCTCAGTAGTCCTCCACCCAGCCAT (reverse) (second PCR step). After amplification, backbone and insert were assembled according to manufacturer’s protocol. The CHIP K30A and H260Q were introduced using the same procedure and primers as for the construction of mCherry-CHIP variants.

Construct containing p53 DBD R249S was a kind gift from Dr. Rina Rosenzweig. His-p53 DBD R249S was obtained via NEBuilder Master Mix (New England Biolabs) using sets of primers for backbone (pProex-1 vector) amplification: ATCTCCGCAAGAAAGGGTAGGGTACCAAGCTTGGCTGTTTTGGC (forward), and GAAGGGACAGAAGATGACATGGATCCCATGGCGCCCTGA (reverse); and insert amplification (p53 DBD R249S sequence): TTCAGGGCGCCATGGGATCCATGTCATCTTCTGTCCCTTCCC (forward), and CAGCCAAGCTTGGTACCCTACCCTTTCTTGCGGAGATTC (reverse). Amplified fragments were assembled according to manufacturer’s instructions (New England Biolabs).

#### Protein expression and purification from *E. coli*

For all constructs, *E. coli* BL21 (DE3) were grown at 37°C in LB supplemented with appropriate antibiotics until $OD_{600}$ of 0.6.

The expression of Hsc70, Hsc70 ΔEEVD and HSPA1A constructs was induced by addition of 1 mM IPTG and allowed to proceed for 3 h at 30°C. Following harvesting, cells were lysed by French press in buffer A (50 mM HEPES pH 7.5, 750 mM KCl, 5 mM $MgCl_2$, 10% glycerol) and purified using 10 mL Ni-NTA resin (Protino). The proteins were eluted using buffer A with 300 mM Imidazole. The 6His-SUMO Tag was removed by an overnight cleavage with Ulp1 protease at 4°C. Cleaved proteins were further separated from the proteases and uncleaved protein fractions by reverse capture Ni-NTA. Next, the proteins were dialyzed against buffer B (20 mM HEPES pH 7.5, 50 mM KCl, 10 mM $MgCl_2$, 10% glycerol), captured on ATP-agarose resin (Sigma), and further eluted in buffer B supplemented with 10 mM ATP. After elution, the proteins were dialyzed against buffer C (50 mM HEPES pH 7.5, 5 mM $MgCl_2$, 100 mM KCl, 10% glycerol).

The expression of DNAJA1, DNAJA2, and DNAJB4 was induced by addition of 1 mM IPTG and allowed to proceed for 3 h at 30°C. Following harvesting, cells were lysed by French press in buffer containing 50 mM HEPES pH 7.0, and 750 mM KCl, and purified using 10 mL Ni-NTA resin (Protino). The proteins were eluted in buffer containing 50 mM HEPES pH 7.0, 500 mM KCl, and 300 mM Imidazole. The fractions containing the highest protein concentrations were pulled and dialyzed against buffer containing 50 mM HEPES pH 7.0, 300mM KCl, 10% glycerol, 0.5 mM EDTA, and 5 mM 2-mercaptoethanol. The 6His-SUMO Tag was removed by an overnight cleavage with Ulp1 protease at 4°C. The cleaved proteins were further separated from the proteases and uncleaved protein fractions by reverse capture Ni-NTA. The proteins were further purified on a HiLoad 16/600 Superdex 200 gel filtration column (GE Healthcare) in final buffer (50 mM HEPES pH 7.0, 150 mM KCl, 10% glycerol, and 5 mM 2-mercaptoethanol).

Ube2D2 was expressed with TEV-cleavable His-Tag, and purified by nickel affinity chromatography (Ni-NTA, Protino) in buffer A (20 mM HEPES pH 7.0, 150 mM KCl, 5 mM 2-mercaptoethanol), and eluted with 500 mM Imidazole. The tag was cleaved by TEV protease, and the protein was further purified by reverse capture Ni-NTA in final buffer (20 mM HEPES, 150 mM KCl, 5 mM 2-mercaptoethanol and 10% glycerol).

The expression of His-p53 DBD R249S was induced by addition of 1 mM IPTG and allowed to proceed for 16-20 h at 18°C. Following harvesting, cells were lysed by French press in 50 mM Sodium phosphate pH 7.1, 150 mM NaCl, 5 mM DTT and purified using 5 mL Ni-NTA resin (Protino). The protein was eluted using Imidazole gradient to 500 mM and further purified on a HiLoad 16/600 Superdex 200 gel filtration column (GE Healthcare).

The untagged p53 DBD R249S was purified as described previously (46)

CHIP, CHIP K30A and CHIP H260Q were purified as described previously (47).

His-luciferase was purified as described previously (28). Untagged luciferase was bought from Promega (E1072), enzyme E1 UBE1 was bought from R&D Biosystems (E-304), bovine ubiquitin was obtained from Sigma (U6253).

All purified proteins were concentrated, aliquoted, snap frozen in liquid nitrogen, and stored at -80°C.

#### Fluorescent microscopy

Fluorescence microscopy was performed using a Stellaris Falcon 8 system (Leica) and a 63x/1.4 oil immersion objectives. For luciferase foci visualization, the HaloTag was labeled by incubating the cells for 30 minutes with 2.5 µM TMR dye and washing for 30 min with cell culture medium. Next, the cells were transferred to cell incubator set for 43°C for 2 h or kept at 37°C (control) and fixed by incubating in 4% paraformaldehyde for 15 min, followed by 3 x 5 min. washes with PBS and kept at 4°C upon imaging. The images were generated with Pulsed White Light Laser as excitation light source using 530 nm wavelength illumination. Images were analyzed using Las X acquisition and analysis software (Leica).

#### Fluorescent lifetime- Forster energy resonance transfer microscopy (FLIM-FRET)

For FLIM-FRET experiments, HeLa cells were seeded on 35 mm μ-Dish cell culture microscopy dish (Ibidi) at a density 200,000 cells/ dish. On the next day, the cells were transiently transfected with FlucDM-HaloTag, EGFP-Hsc70, and indicated variant of mCherry-CHIP (WT/K30A/H260Q). 24 hours post-transfections the cells were labeled with Janelia Fluor 646 (JF646) dye by replacing 1/5 cell medium with 200 nM JF646 solution in DMSO and incubated for 15 min. in cell culture incubator. Next, the medium with JF646 was replaced with fresh culture medium prewarmed to 37°C. Firstly, the samples were analyzed before stress (live-cell incubation chamber set to 37°C and 5% $CO_2$). Next, the cells were transferred to cell incubator set for 43°C and 5% $CO_2$ for 2 h, and subsequently imaged in live-cell incubation chamber set to 43°C and 5% $CO_2$ (stress conditions). Lastly, the cells were transferred back to the cell incubator set to 37°C and 5% $CO_2$ for 2 h to allow for recovery from stress, and imaged in live-cell incubation chamber set back to 37°C and 5% $CO_2$ (recovery conditions).

Fluorescence lifetime measurements were performed on a Leica STELLARIS 8 Falcon laser scanning confocal microscope equipped with a White Light Laser (WLL) and time-correlated single-photon counting (TCSPC) capability. Samples were imaged using an HC PL APO CS2 63×/1.40 OIL immersion objective (NA = 1.40). Pulsed excitation at 488 nm was used for EGFP, and fluorescence emission was collected between 495-560 nm using a Leica HyD X detector operated in photon-counting mode. To confirm acceptor expression, mCherry was excited at 561 nm with emission collected between 590-650 nm on a HyD S detector. The expression of FlucDM-HaloTag:JF646 was confirmed by excitation of JF646 at 647 nm with emission collected between 675-775 nm on a HyD X detector. Images were acquired in sequential line/frame mode at a spatial resolution of 1352 × 1352 pixels, with a 1.92 × optical zoom, a scan speed of 400 Hz in bidirectional mode, and a pinhole setting of 1.00 Airy Unit (AU). To obtain adequate photon statistics for lifetime determination, 3 frames were accumulated per acquisition. The median detection of

300-500 photons/pixel was achieved for all analyzed conditions and kept in this range to allow for comparison between experimental groups.

FLIM-FRET calculations were performed on a pixel-by-pixel basis using the phasor plot module in the Leica LAS X Falcon software. Unquenched donor lifetime coordinates were established using the EGFP-Hsc70 donor-only control. Background autofluorescence was identified using non-transfected cells and incorporated into the phasor calculation to account for cellular background. A theoretical FRET trajectory connecting the unquenched donor cluster and the background point was generated within the LAS X software, and FRET efficiencies for co-expressing samples were determined by projecting pixel phasor populations along this trajectory.

#### Fluorescence recovery after photobleaching (FRAP)

For FRAP analysis, the HeLa cells expressing FlucDM-HaloTag, EGFP-Hsc70 and indicated CHIP variant were stained with Janelia Fluor 646 (JF646) dye as described above. The cells were transferred to cell incubator set for 43°C for 2 h (stress) or for 2 h at 43°C with additional 2 h at 37°C (recovery). As a control, the cells were maintained at 37°C (no stress). FRAP experiments were performed using Zeiss Elyra PS.1 confocal laser scanning and structured illumination microscope equipped with EC Plan-Neofluar 10x/0.30 M27 objective (Zeiss Life Sciences Solutions). FRAP was performed by 20 consecutive bleaching pulses using the 561 nm and 633 nm lasers at 100% intensity within a defined region of interest (green circles) at the FlucDM-HaloTag:JF646. Fluorescence recovery was measured every 30 ms for 9 min and plotted as a percentage of baseline fluorescence.

#### Luciferase activity assay

To analyze the enzymatic activity of FlucDM-HaloTag in cells, HeLa cells were seeded on 96-well white cover glass bottom plates and transfected with pCI-neo FlucDM-HaloTag and pNL1.1 Nluc as described above. On the next day, cells were moved to the 43 °C cell incubator or kept at 37 °C (control) for 2 h and the activity of FlucDM-HaloTag was assayed using Nano-Glo Luciferase Assay System (Promega, Madison WI). Assays were read with the BioTek microplate reader (Agilent Technologies) and the signal was normalized to NanoLuc luminescence according to the kit’s instruction.

#### Ubiquitin activation

For experiments involving ubiquitylation, the ubiquitin (550 $\mu M$) was activated by incubating with 500 nM enzyme E1 (UBE1) (R&D biosystems) and 5 $\mu M$ E2 (Ube2D2) for 30 min. at 37 °C in buffer containing 25 mM Hepes pH 8.0, 75 mM KCl, 15 mM $MgCl_2$, 2 mM DTT and 5 mM ATP. The reaction mix was then diluted 5-fold into the reaction with chaperones and CHIP.

#### Biolayer interferometry (BLI)

His-luciferase was unfolded by dilution in HKM buffer (25 mM Hepes pH 8.0, 75 mM KCl, 15 mM $MgCl_2$) with 6 M Urea to 0,5 mg/ mL and immobilized on Ni-NTA BLI sensor (Sartorius). To obtain luciferase aggregates, BLI sensor covered in His-luciferase was submerged in the solution of fresh luciferase in HKM buffer and incubated at 44°C for 10 minutes, and then washed in HKM buffer for 5 min.

For the BLI experiments, the baselines, chaperone binding steps, and dissociation steps were performed in binding buffer (25 mM Hepes pH 8.0, 75 mM KCl, 15mM $MgCl_2$, 2 mM DTT, 5 mM ATP). The binding step was performed for 2700 s., followed by dissociation step for 1000 s., or as indicated on the graph. For binding, the BLI sensor with immobilized urea-unfolded or thermally aggregated luciferase was submerged in the binding buffer with chaperones, activated ubiquitin and CHIP (or as described in figure legends). The concentrations of proteins are indicated in figure legends. Dissociation was performed by transfering the sensor to the buffer without chaperones. All BLI experiments were performed on BLitz instrument (ForteBio).

#### BLI sensor stripping

Sensor stripping was performed upon the end of BLI binding step by submerging the sensor tip in 4x Laemmli sample buffer (0,25% [w/v] bromophenol blue, 25% glycerol, 50 $\mu$M 2-mercaptoethanol, 2% sodium dodecyl sulphate, 62,5 mM Tris-HCl pH 6.8) supplemented with 50 mM EDTA and boiling at 95 °C for 5 minutes. Next, the samples separated on 12% SDS-PAGE gel in a running buffer containing 25 mM Tris, 192 mM Glycine and 1% SDS, under fixed voltage (150 V) for 1,5 hours and subjected to immunoblotting. The solution fraction was prepared by mixing the BLI run solution with 4x Lammeli sample buffer and boiling at 95°C for 5 minutes, followed by SDS-PAGE and immunoblotting.

#### Immunoblotting

Proteins were transferred from gels onto nitrocellulose blotting membranes (Cytiva). The membranes were subsequently blocked with 3% milk in TBS-T for 30 minutes, washed with TBS-T (3 x 5 min.) and incubated with primary antibodies against the indicated proteins for 1 hour at room temperature, followed by washing and incubation with appropriate HRP-conjugated secondary antibodies for 1 hour at room temperature. All blots were visualized with a ChemiDoc Imager (BioRad) and quantified in ImageJ (NIH). Densitometric analysis of western blot bands was performed using ImageJ after local background subtraction. To compare relative intensities across independent replicates, raw band intensities within each individual blot were normalized to the sample exhibiting the maximum signal intensity, which was assigned a relative value of 1.0.

The following antibodies were used: Hsp70 (5A5, ab2787, abcam, 1:1000 dilution), DNAJA1 (11713-1-AP, Proteintech, 1:2000 dilution), CHIP (Stub1) (55430-1-AP, Proteintech, 1:1000 dilution), Luciferase (ab21176, abcam, 1:5000 dilution), p53 (Pab 240, sc-99, Santa Cruz Biotechnology, 1:500 dilution), Goat anti rabbit IgG-HRP (BioRad, 1:10 000 dilution), goat anti mouse IgG-HRP (BioRad, 1:10 000 dilution).

#### Dynamic light scattering (DLS)

Samples containing 0,5 mg/ mL recombinant firefly luciferase (Promega) were prepared either by dilution in guanidinium chloride buffer (GdmCl-treated luciferase) or incubated at high temperature (48 °C; thermal aggregate). GdmCl treated luciferase was diluted to 0,5 mg/mL into HKM-D buffer (25 mM Hepes pH 7.5, 50 mM KCl, 10 mM $MgCl_2$, 2 mM DTT) supplemented with 6 M guanidinium chloride and incubated for 40 min. at 30 °C. Thermal luciferase aggregates were prepared by diluting luciferase to 0,5 mg/mL into HKM-D buffer supplemented with 6 M Urea and incubated for 10 min at 48°C.

For p53 DBD R249S measurement, p53 was diluted to 0,5 mg/mL in buffer containing 25 mM Hepes pH 8.0, 75 mM KCl and 15 mM $MgCl_2$ and incubated for 1 h at 37°C or on ice (control).

All samples were subjected to dynamic light scattering (DLS) measurements performed on Zetasizer Nano (Malvern Panalytical) using a laser wavelength 633 nm and operating with a scattering angle 173°. Ultra-Micro Cell quartz cuvette were used, with a sample volume of 50 µL. For each sample, 7-12 reads were acquired and processed, and the experiments were performed 3 times with similar results.

#### Supernatant/ pellet fractionation

To quantify the amount of soluble/ insoluble luciferase upon GdmCl-treatment or thermal aggregation, luciferase was prepared as mentioned above and centrifuged at 10,000g for 10 minutes at 4°C, and fractioned into supernatant and pellet. The fractions were subsequently mixed with 4x Laemmli and analyzed by SDS-PAGE on 12% gel, followed by Coomassie blue staining or immunoblotting with anti-luciferase antibodies.

#### Luciferase folding assay

Luciferase folding was performed as previously described (6) with our modifications. Briefly, recombinant firefly luciferase (Promega) (0,2 µM) was incubated at 30°C for 40 minutes in HKM-D buffer supplemented with 6 M guanidinium chloride (25 mM HEPES-KOH pH 7.5, 50 mM KCl, 10 mM $MgCl_2$, 2 mM DTT, 6 M guanidinium chloride). The folding was initiated by 150-fold dilution of luciferase into folding buffer (25 mM HEPES-KOH pH 7.5, 50 mM KCl, 10 mM $MgCl_2$, 1 mM DTT, 1 mM ATP, 20 mM Creatine phosphate, 6 µg creatine kinase) with indicated chaperones and incubated at 30°C. Luminescence was measured by taking 1 µl of reaction and mixing with 9 µl of luciferase reagent (Promega) after 0, 20, 40, 60, 80, 120 min. on GloMax luminometer (Promega). The chaperones concentrations used are indicated in figures legends.

#### Luciferase disaggregation assay

Luciferase disaggregation was performed as described previously (9) with modifications. Briefly, recombinant firefly luciferase (Promega) (20 µM) was denatured in HKM-D buffer supplemented with 7 M Urea (25 mM HEPES-KOH pH 7.5, 50 mM KCl, 10 mM $MgCl_2$, 2 mM DTT, 7 M urea) by incubation at 25°C for 10 min. and then heat aggregated by incubation at 48°C for additional 10 min. Luciferase aggregates were then diluted 100-fold into reaction with indicated chaperones and incubated for a 4 h at 25°C. Luminescence was measured by taking 1 μl of reaction and mixing with 9 μl of luciferase reagent (Promega) after 0, 20, 40, 60, 80, 120, 180 and 240 min. on GloMax luminometer (Promega). The chaperones concentrations used are indicated in figures legends.

#### p53 aggregation prevention assay

For p53 aggregation prevention assay, the chaperones (Hsc70, DNAJA1) were incubated with 5 μM CHIP with ubiquitin system (100 nM enzyme E1 (UBE1) (R&D biosystems) and 1 μM E2 (Ube2D2)) with or without ubiquitin (110 μM) for 2 h at 30 °C. Next, p53 DBD R249S (2 μM) was added to the chaperones, and the reaction was incubated at 37°C for 1.5 h. Following incubation, the reaction was centrifuged at 21,000g for 30 min., at 4 °C. The supernatant was collected and dot-blotted on nitrocellulose membrane using Minifold I Dot-blot system (Whatman) and subjected to immunoblotting as described above.

#### Statistical analysis

All statistical calculations were performed using GraphPad Prism 11 Software.

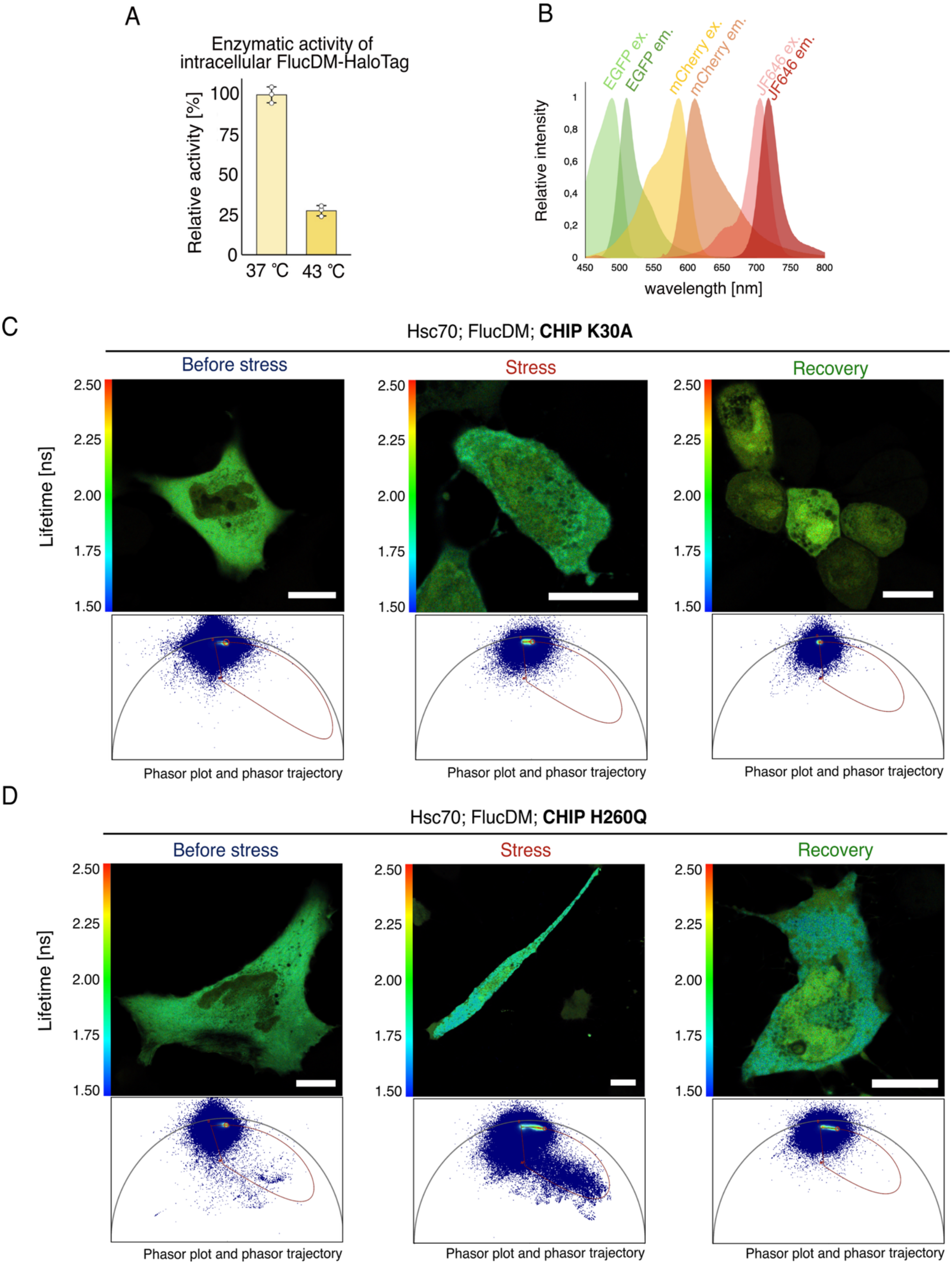



**Figure S1. FLIM-FRET analysis of Hsp70-CHIP interactions on aggregated FlucDM.** **(A)** Activity of FlucDM-HaloTag in cells incubated at 37 °C or 43 °C for 2 h. **(B)** Plot representing excitation and emission spectra for EGFP, mCherry and Janelia Fluor 646 (JF646). EGFP-mCherry constitutes a FLIM-FRET pair. **(C-D)** Lifetime images of HeLa cells expressing EGFP-Hsc70, mCherry-CHIP K30A (C) or H260Q (D) and FlucDM-HaloTag:JF646 taken before stress, during stress and at recovery. Lifetime channel shows the fluorescent lifetime of EGFP-Hsc70 molecules. Phasor plot is a graphical representation of fluorescent lifetime data, where points representing shorter lifetimes cluster to the right-hand side of the 2D space. Phasor trajectory (red line) is determined by connecting clusters representing the autofluorescence signal, donor-only signal and donor with acceptor signal, and allows for calculating the FRET efficiency (presented in Fig. 1 F, G). Scale bar: 15 µm.

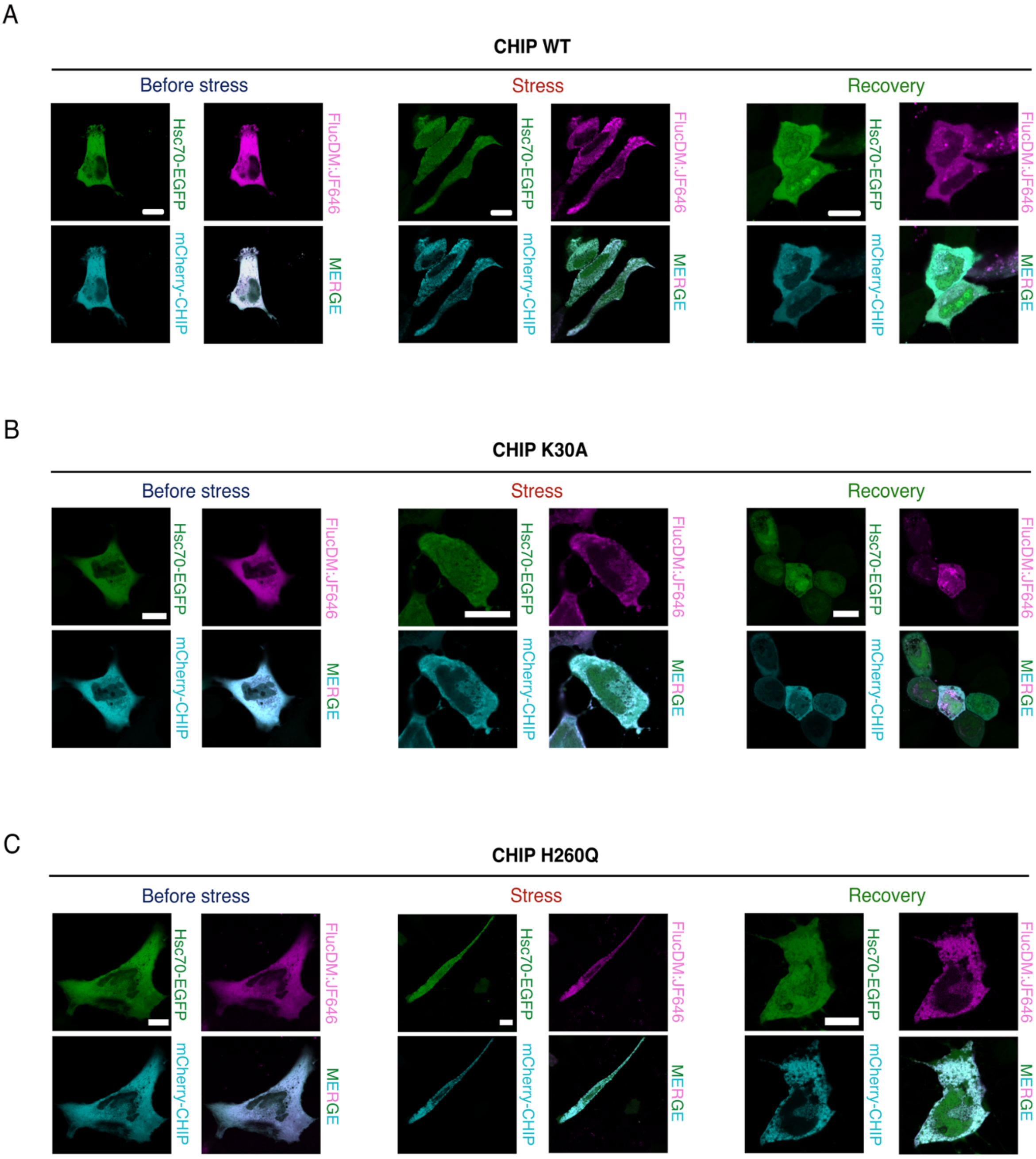


**Figure S2. Fluorescent images of triple-transfected HeLa cells. (A-C)** Fluorescent images of HeLa cells triple transfected with EGFP-Hsc70, mCherry-CHIP WT (A), K30A (B), or H260Q (C) and FlucDM-HaloTag:JF646 taken before stress, during stress and at recovery. Scale bar: 15 μm.

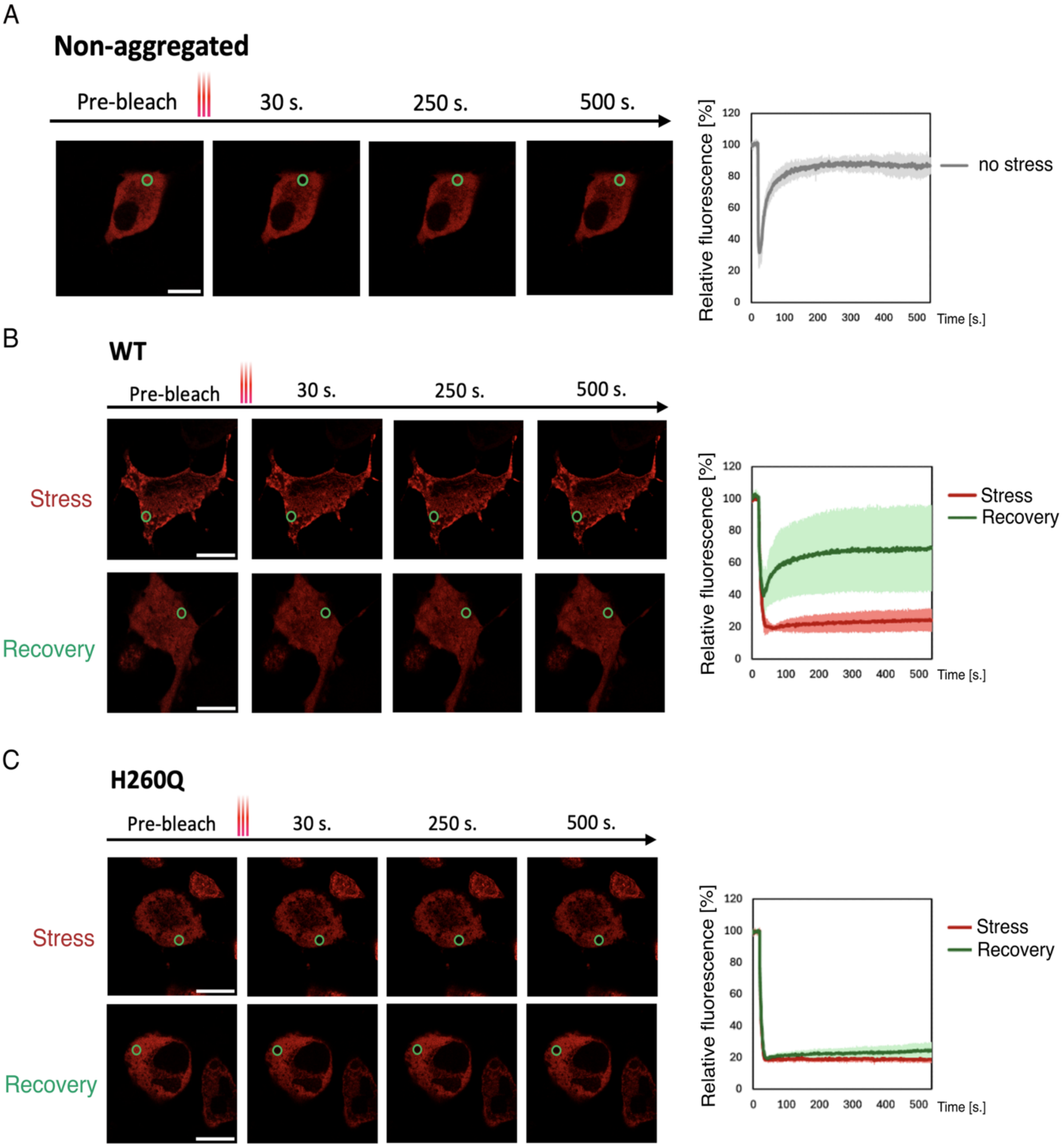


**Figure S3. FRAP analysis of FlucDM-HaloTag upon expression of Hsc70 and CHIP variants. (A)** FRAP of non-aggregated FlucDM-HaloTag. Left: Fluorescence images of photobleaching experiments in HeLa cells expressing FlucDM-HaloTag. Green circle represents photobleached area. Scale bar: 10 μm. Right: Curve is an average of FRAP recovery curves from seven separate cells. Shaded area represents the SD. **(B-C)** FRAP of FlucDM-HaloTag upon incubation of cells for 2 h at 43 °C (stress) or after recovery (additional 2 h at 37°C) in cells transiently transfected with FlucDM-HaloTag, EGFP-Hsc70 and mCherry CHIP WT (B) or H260Q (C). Green circle represents photobleached area. Scale bar: 10 μm. Left: fluorescence images of photobleaching experiments in stress or recovery. Right: curve is an average of FRAP recovery curves from seven separate cells. Shaded area represents the SD.

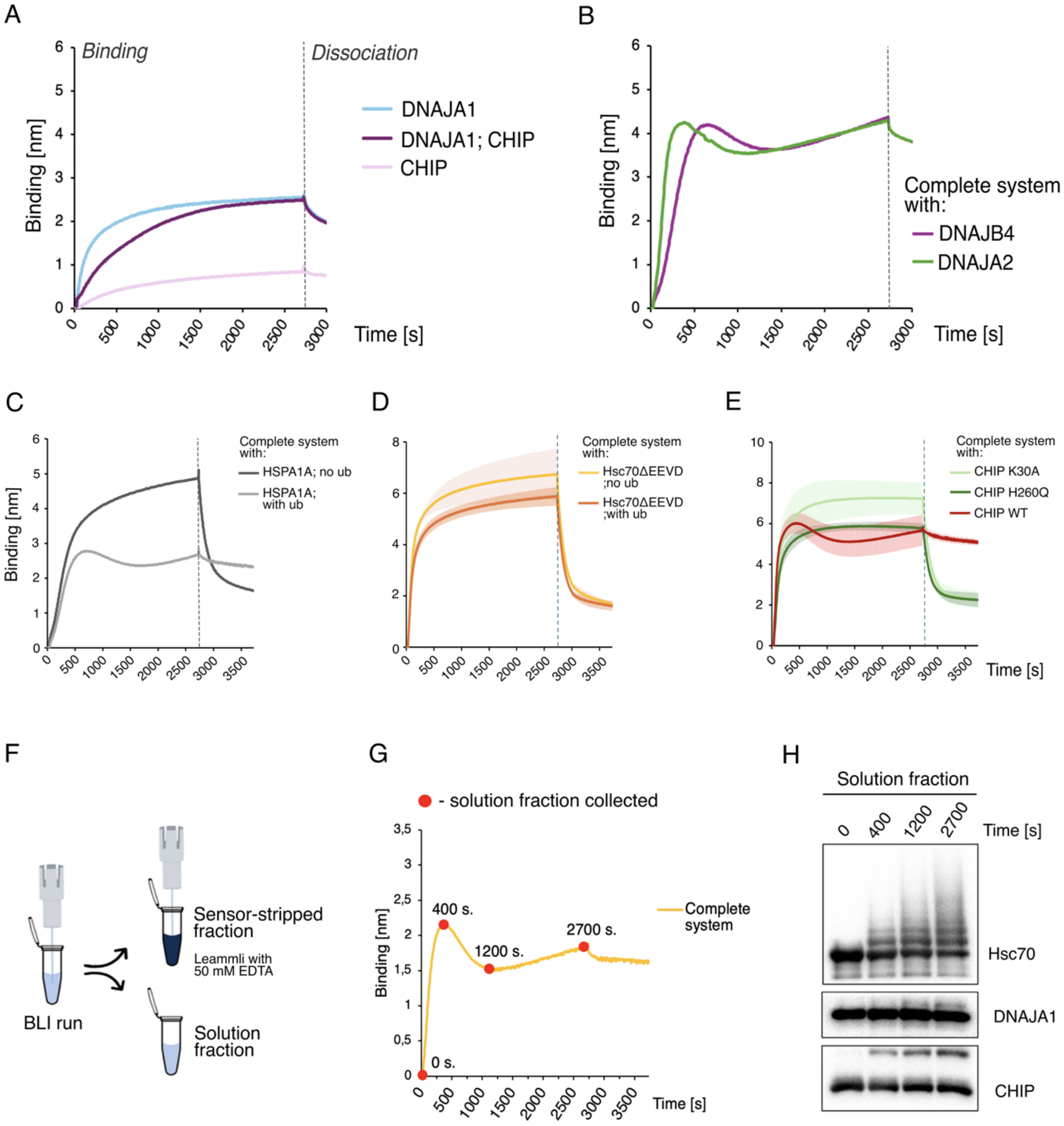



**Figure S4. *In-vitro* analysis of chaperones interactions with unfolded luciferase.** **(A)** Binding of DNAJA1 alone, CHIP alone or DNAJA1 with CHIP to urea-unfolded luciferase immobilized on BLI sensor. The proteins concentrations: 1 μM DNAJA1, 1 μM CHIP. **(B)** Binding of Complete system with DNAJB4 or DNAJA2 to urea-unfolded luciferase immobilized on BLI sensor. The Complete system consisted of: 2 μM Hsc70, 1 μM DNAJA2 or DNAJB4, 1 μM CHIP, 100 nM E1, 1 μM UBE2D2 E2, 100 μM ubiquitin. **(C)** Binding kinetics for the chaperone system containing 2 μM HSPA1A in the presence of Complete system with or without ubiquitin. Other protein concentrations as in B, with DNAJA1 at 1 μM . **(D)** Binding kinetics for chaperone system containing 2 μM Hsc70ΔEEVD variant. Other protein concentrations as in B with DNAJA1 at 1 μM. **(E)** Binding kinetics for chaperone system containing CHIP WT and mutants- H260Q (non-ubiquitylating) and K30A (non-binding to Hsc70). CHIP mutants were used at 1 μM concentration. Other protein concentrations as in B. **(F)** Schematic of sensor stripping for sensor-fraction, or solution fraction collected after BLI run. **(G)** Binding of chaperones to sensor covered with thermally-aggregated luciferase (protein concentrations as in B, Hsp105 (0,2 μM) was additionally present). Red circles indicate timepoint at which the solution fractions were collected to analyze the proteins composition by immunoblotting. The representative BLI experiment of at least three independent repeats is shown. **(H)** Solution fractions as indicated in panels F, G. The samples were resolved by SDS-PAGE and immunoblotted with anti-Hsc70, anti-DNAJA1 and anti-CHIP antibodies as indicated.

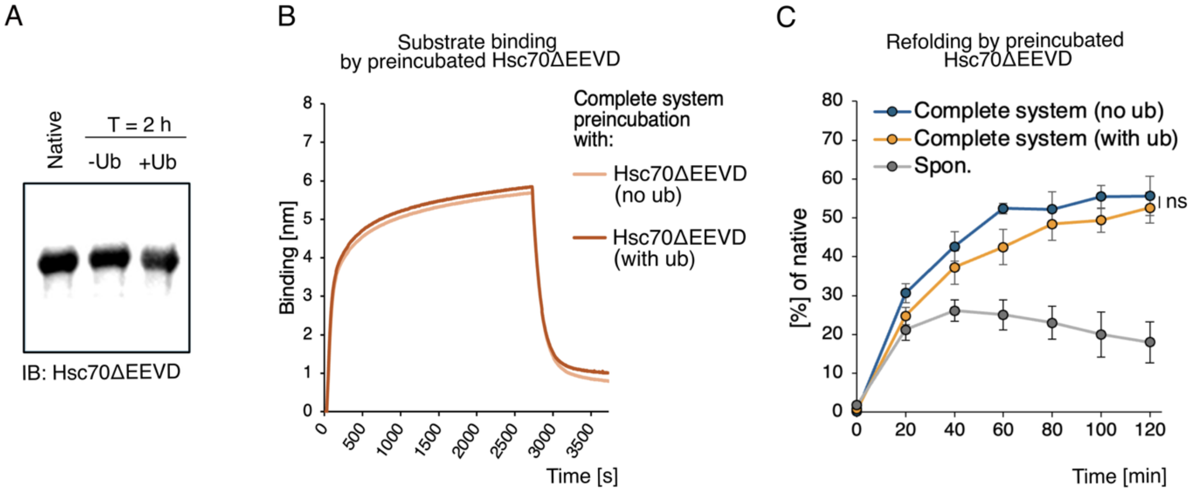



**Figure S5. Initial incubation of Hsc70ΔEEVD with ubiquitylating CHIP doesn’t affect its functions.** **(A)** The chaperones (2μM Hsc70 ΔEEVD, 1 μM DNAJA1) were initially incubated for 2 hours with CHIP and ubiquitin system (1μM CHIP, 100 nM E1 and 1 μM UBE2D2 E2 with or without 100 μM ubiquitin). Samples were resolved by SDS-PAGE and immunoblotted with anti-Hsc70 antibodies. **(B)** Binding of preincubated Hsc70ΔEEVD to BLI sensor covered with urea-unfolded luciferase. The chaperones concentrations as in A. **(C)** Luciferase refolding by Hsc70ΔEEVD. The chaperones (2 μM Hsc70, 1 μM DNAJA1) were initially incubated for 2 hours with CHIP and ubiquitin system (1μM CHIP, 100 nM E1 and 1 μM UBE2D2 E2 with or without 100 μM ubiquitin). The refolding was performed in the presence of 0,2 μM Hsp105. Grey line (Spon.) represents spontaneous refolding. All experiments were repeated at least 3 times, and data represent mean ± SD. Statistical significance was determined using an unpaired t-test (ns- nonsignificant).

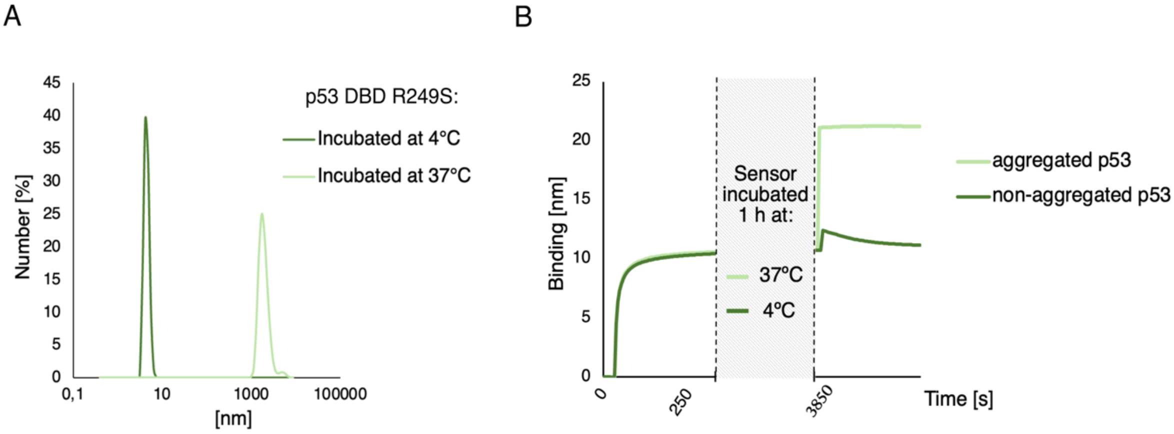



**Figure S6. Dynamic light scattering and BLI immobilization of p53 DBD R249S on BLI sensor. (A)** Dynamic light scattering (DLS) of p53 DBD R249S incubated for 1 h at 4 °C or 37 °C. **(B)** Immobilization of p53 DBD R249S on BLI sensor. The Ni-NTA BLI sensor was incubated with His-p53 DBD R249S (anchoring p53 layer), and upon saturation, the sensor was transferred to a new tube containing p53 DBD R249S and incubated for 1 h at 4 °C or 37 °C (aggregated p53 layer). After incubation, the sensor was transferred to BLI instrument to detect the level of on-sensor aggregated p53. Representative BLI curve of at least 3 independent repeats is shown.

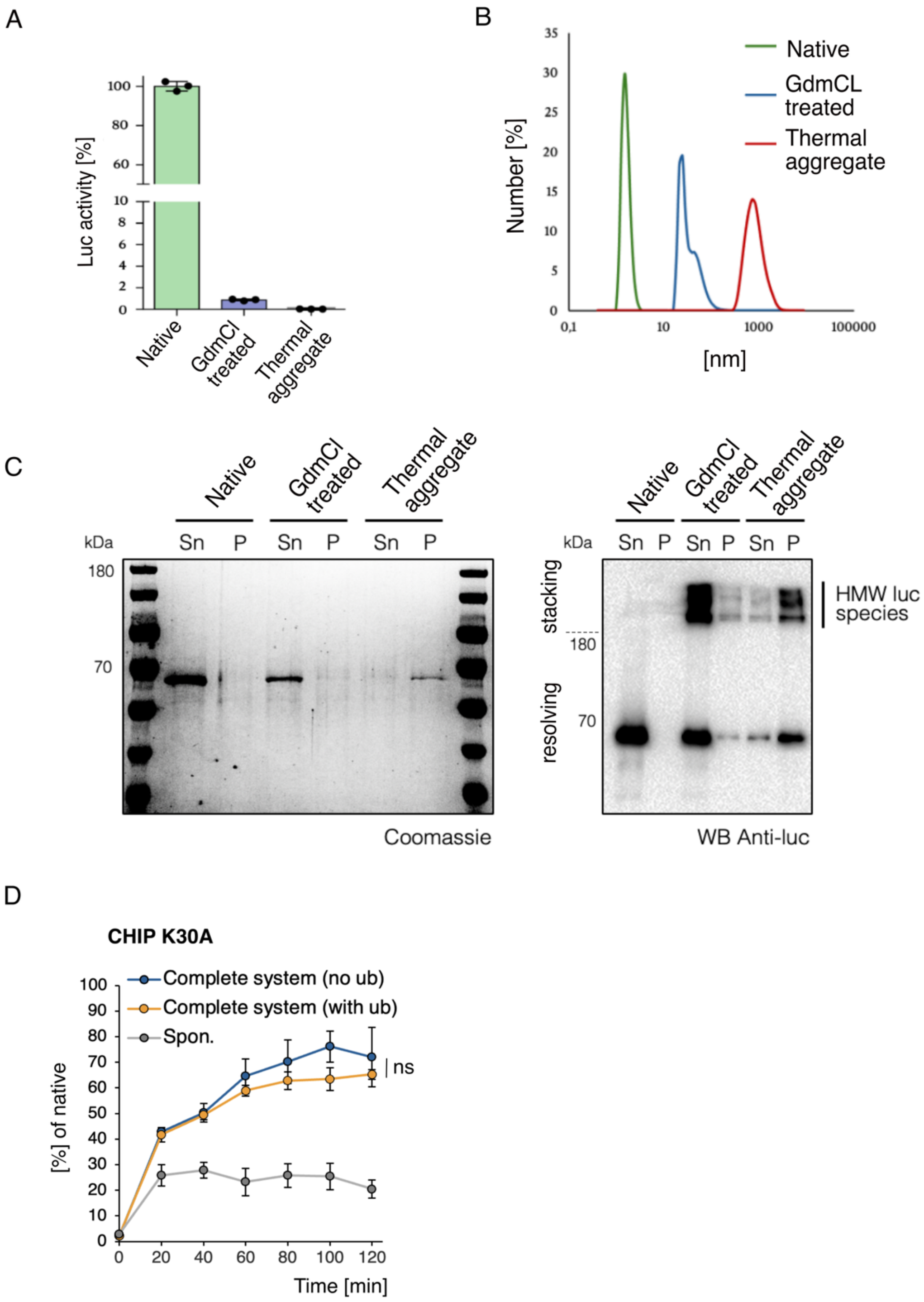


**Figure S7. Characterization of guanidinium chloride treated or thermally aggregated luciferase and its refolding in the presence of K30A or H260Q CHIP variants.**
**(A)** Enzymatic activity of luciferase: Native, 6 M guanidinium chloride (GdmCl) treated or thermally aggregated at 48 °C. **(B)** Dynamic light scattering (DLS) of luciferase in native state, treated with 6 M GdmCl or aggregated at 48 °C. **(C)** Native, GdmCl-treated or thermally aggregated luciferase were subjected to supernatant/ pellet fractionation, the samples were then resolved by SDS-PAGE and stained with Coomassie staining (left), or immunoblotted using anti-luciferase antibodies (right). HMW- high molecular weight luciferase species present in stacking gel. Sn- supernatant, P- pellet. **(D)** Folding of GdmCl-treated luciferase in the presence of Hsp70 WT and CHIP K30A. The chaperones (2 μM Hsc70, 1 μM DNAJA1, 0,2

μM Hsp105), CHIP (1 μM) and ub system (100 nM E1 and 1 μM UBE2D2 E2) with/ without activated ubiquitin (100 μM) were added to GdmCl-treated luciferase. Spontaneous (Spon.) luciferase folding was observed by injecting GdmCl-treated luciferase to reaction buffer without the addition of other proteins. All experiments were repeated at least 3 times, and data represent mean ± SD. Statistical significance was determined using an unpaired t-test (ns-nonsignificant).
